# Reassignment of the Arginine Codon CGA to a Translation Stop Coupled to Concerted aRF1 Remodeling and Conserved Internal R123 Selection in Cultured Thermoacidophilic Archaea (*Tardisphaera*)

**DOI:** 10.64898/2026.12.01.769425

**Authors:** Pratik Koppikar

## Abstract

Reassigning a sense codon to a translation stop is among the rarest transitions in genetic code evolution, long thought confined to eukaryotic organelles. Although recent metagenomic screens have proposed prokaryotic candidates, how archaeal release factors evolve new stop recognition and a mechanistically characterized archaeal pure-culture model remained absent. Scanning 2,339 prokaryotic genomes, we show that an entire family of thermoacidophilic archaea, *Tardisphaeraceae* (GTDB f__UBA168, *Thermoproteota*), has reassigned the arginine codon CGA to a major translation stop. This four-stop code (UAA, UAG, UGA, CGA) is fixed across all 13 high-quality family genomes, including two pure-culture type strains (*Tardisphaera miroshnichenkoae* and *Tardisphaera saccharovorans*), and absent from all 19 sister genomes. Internal CGA codons collapse roughly 100-fold while C-terminal CGA accounts for one-fifth of all stops, supported by open reading frame restoration, archaeal poly-T terminators, an overlapping CGATG stop–start junction, and cross-species stop swaps. Mechanistically, every *Tardisphaeraceae* genome remodels all three stop-recognition loops of single-copy archaeal release factor 1 (aRF1), a close homolog of human eRF1, forming a triple-loop architecture unique across 463 archaeal genomes. Rather than losing its cognate tRNA, *Tardisphaera* retains a weakened tRNA-Arg(UCG) alongside a sole conserved internal CGA inside aRF1 (R123), supporting a testable negative-feedback clamp. We also release validated four-stop genome re-annotations repairing roughly 20% of standard-code loci and proteomics targets for confirmation in culture.

## 1. Introduction

The standard genetic code partitions the 64 RNA triplets into 61 amino-acid-encoding sense codons and three translation termination (stop) codons: UAA, UAG, and UGA. This assignment is enforced simultaneously by dozens of transfer RNAs (tRNAs), aminoacyl-tRNA synthetases, and class-1 peptide chain release factors, creating strong evolutionary inertia against altering the meaning of any codon once a lineage has grown beyond a minimal gene set. Even so, departures from the canonical code have evolved independently across all three domains of life. Nearly all documented nuclear and prokaryotic deviations fall into two classes: stop-to-sense reassignments (such as UGA to tryptophan in *Mycoplasma* and *Spiroplasma*, UGA to glycine in *Absconditabacterales*, and UAG to pyrrolysine or canonical amino acids in methanogenic archaea and select bacteria) and sense-to-sense swaps such as CUG recoding in *Candida* yeasts or rare arginine codon reassignments in bacteria (Shulgina & Eddy, 2021; Kivenson et al., 2025).

The inverse transition, reassigning an amino-acid-encoding sense codon to a translation stop, faces a far steeper evolutionary barrier. Converting a stop codon to a sense codon only requires a subset of gene termini to switch to one of the two remaining stops before a suppressor tRNA arises. By contrast, turning a sense codon into a functional stop requires purging that triplet from hundreds or thousands of internal coding positions throughout the genome while simultaneously remodeling a class-1 release factor to recognize a new nucleotide without triggering lethal premature termination at related sense codons. For decades, sense-to-stop reassignments were therefore observed exclusively inside tiny, mutationally biased eukaryotic organellar genomes, including UUA, UCA, and AGA/AGG stops in protist, algal, and vertebrate mitochondria (Žihala et al., 2020; Krüger et al., 2023; Saurer et al., 2023), as well as UUA/UUG mitochondrial stops in pedinophyte green algae and UUA/UCA stops in pedinophyte-derived dinoflagellate plastids (Barcytė et al., 2025).

In 2026, large-scale computational screens of prokaryotic genome catalogs broke this organellar boundary. First, Melnykov (2026a, 2026b) introduced the fast *k*-mer-based algorithm KACI and proposed CGA as a stop codon, paired with CGG-to-tryptophan recoding, in two uncultivated Asgard archaeal metagenome-assembled genomes (MAGs) of *Njordarchaeales* family JAMOTR01. That proposal rested on the disappearance of CGA within conserved protein domains and the loss of tRNA-Arg(UCG), with the author noting that domain absence alone *“does not allow direct inference of stop codons*.*”* Second, Xu (2026) directly screened protein C-termini across the Genome Taxonomy Database (GTDB) and discovered bacterial UUA-to-stop reassignment in a clade of *Polyangiaceae* myxobacteria, including the prey-dependent co-culture strain 1-FT3.2. This bacterial reassignment was accompanied by tRNA-Leu(UAA) loss and convergent mutations in bacterial release factor 2 (L201F and SPF to SPY), and Dhillon (2026) subsequently extended the same bacterial trajectory to *Glycomycetaceae* and *Chloroflexota* QHBQ01. Xu’s raw intermediate table (`arm_b_candidates.tsv`), marked as containing unclaimed non-TTA candidates, also listed two archaeal accessions from the anonymous GTDB genus g__UBA168 (GCA_046534355.1 and GCA_050886295.1) among 31 rows. Dhillon (2026) later flagged CGA enrichment at gene ends in an unrelated *Thermoproteota* archaeon, *Conexivisphaera* (class *Nitrososphaeria*), where no release factor changes were found, and briefly pointed to UBA168 in Xu’s table without further analysis.

The archaea designated GTDB family f__UBA168 belong to order *Marsarchaeales* within phylum *Thermoproteota*, a deep-branching group of thermoacidophilic archaea inhabiting acidic, iron- and sulfur-rich hot springs (65–80 ^*◦*^C, pH 2–4) across Yellowstone, Kamchatka, and the Kuril Islands. Independently of the genetic-code screens, Prokofeva et al. (2025) isolated and cultivated the first pure axenic representatives of this family from Kamchatka and Kuril acidic hot springs. They described two polysaccharide-degrading type strains, *Tardisphaera miroshnichenkoae* MP-3918^T^ (GCA_050886295.1, closed circular chromosome CP117708.1) and *Tardisphaera saccharovorans* AK-3817^T^ (GCA_046635845.1), establishing class *Tardisphaeria*, order *Tardisphaerales*, and family *Tardisphaeraceae* (= GTDB f__UBA168). Both genomes were annotated under standard NCBI Translation Table 11, overlooking any departure from the universal genetic code. Unlike bacteria, which partition stop decoding between two class-1 release factors (RF1 for UAA/UAG and RF2 for UAA/UGA), archaea rely on a single omnipotent release factor, aRF1, that is directly homologous to eukaryotic and human eRF1 (ETF1). Natural evolutionary remodeling of an archaeal release factor to decode a novel base at codon position 1 therefore probes the exact same conserved decoding pocket that enforces stop specificity, and is targeted by premature-stop readthrough modulators, in human ribosomes.

Here, through an independent alignment-based scan of 2,339 high-quality GTDB R232 prokaryotic genomes, we establish that the entire *Tardisphaeraceae* (f__UBA168) family operates a four-stop archaeal genetic code (UAA, UAG, UGA, CGA). We show how four orthogonal genomic signatures verify active CGA termination across the closed *T. miroshnichenkoae* chromosome, uncover an archaeon-unique concerted triple-loop remodeling of single-copy aRF1 that maps onto the conserved decoding cleft of ribosome-bound human eRF1, resolve an unexpected tRNA-Arg(UCG) attenuation trajectory (G37 to A37) coupled to extreme purifying selection locking a sole internal CGA codon inside aRF1 itself (Figure 1), and provide complete, error-free four-stop genome re-annotations and LC–MS/MS proteomics targets for the community.

**Figure 1.**
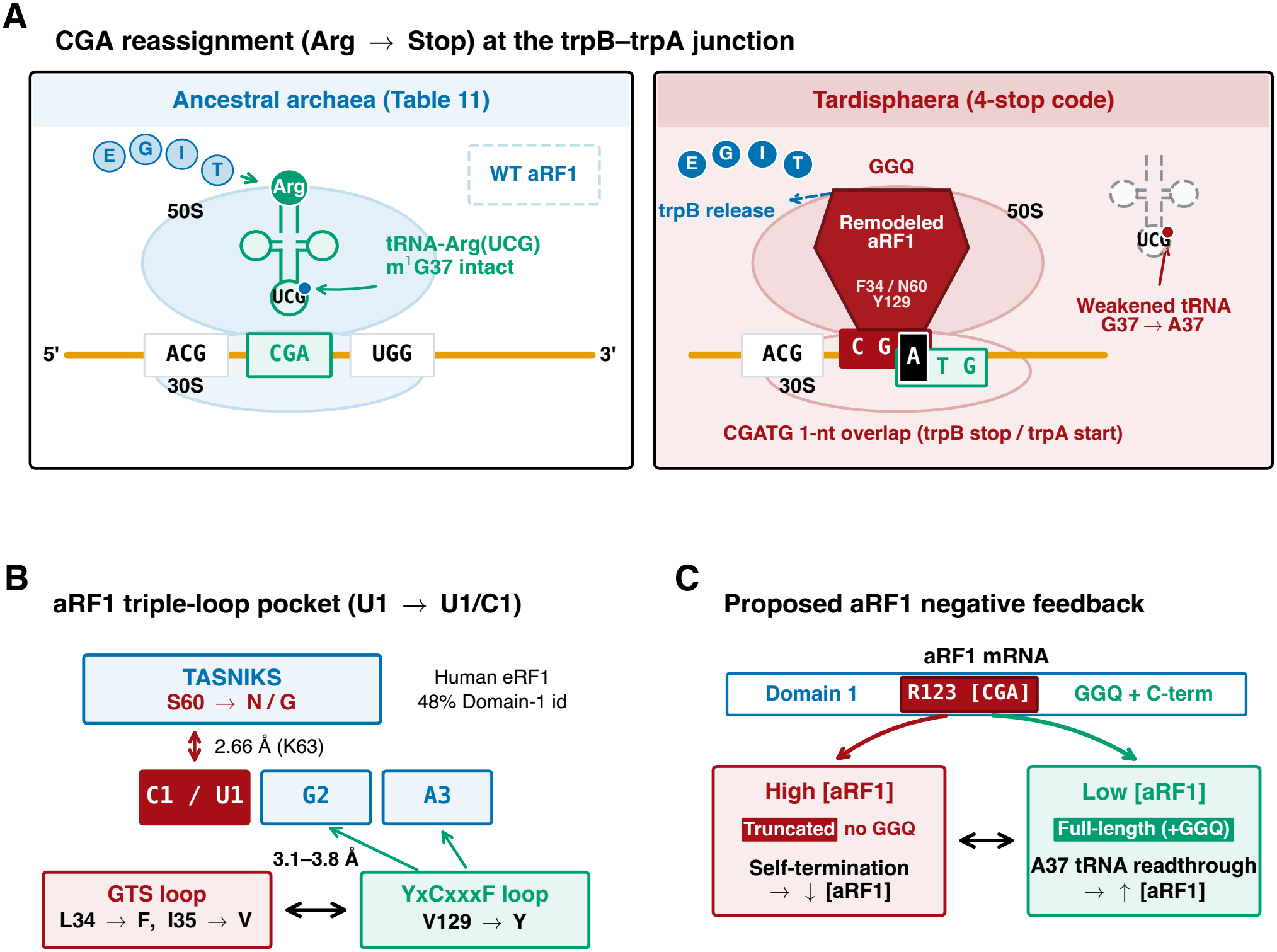
Conceptual overview of CGA-to-stop reassignment, aRF1 remodeling, tRNA attenuation, and proposed release-factor autoregulation in *Tardisphaera* (f__UBA168). **(A)** Comparison of the ancestral archaeal genetic code in sister family f__Marsarchaeaceae (left: intact m^1^G37 tRNA-Arg(UCG) decodes CGA as arginine while wild-type aRF1 ignores CGA) versus the reassigned four-stop code in *Tardisphaera* at the real *trpB*–*trpA* CGATG 1-nt overlap junction (right: triple-loop remodeled aRF1 cleanly releases *trpB* at CGA, while retained tRNA-Arg(UCG) is weakened by G37 to A37). **(B)** Coupled remodeling of the aRF1 TASNIKS, GTS, and YxCxxxF loops around the position-1 (U1 to U1/C1) decoding cleft, paralleling homologous human eRF1 (3JAI/8SCB). **(C)** Proposed homeostatic negative-feedback model at aRF1’s sole conserved internal CGA (R123), clamping active [aRF1] via kinetic competition with weakened A37 tRNA-Arg(UCG).

## 2. Results

### 2.1 Prokaryome-wide scan identifies *Tardisphaera* (f__UBA168) as a CGA sense-to-stop outlier

To identify non-standard coding behaviors without trusting standard-code gene predictions, we aligned raw genomic DNA from 2,339 high-quality GTDB R232 genomes directly against 576,073 reviewed UniProtKB/Swiss-Prot proteins via frameshift-aware DIAMOND blastx. This panel spans 1,820 bacterial orders (1,843 genomes) and 494 archaeal families (496 genomes) at CheckM2 completeness *≥* 85% and contamination *≤* 5%. For every genome and all 61 sense codons depleted below 0.4% internally, we scored peak C-terminal stop enrichment as the maximum of exact C-terminal frequency and 5-codon downstream window frequency (0–+12 nt past conserved ends lacking a canonical stop), divided by high-confidence internal coding frequency.

Across all 2,339 prokaryotic genomes, a single lineage rose more than 75-fold above the entire bacterial and archaeal background (Figure 2A; Supplementary Table S1). *Tardisphaera miroshnichenkoae* MP-3918^T^ (GCA_050886295.1, GTDB f__UBA168) displayed a 6,737.4-fold exact C-terminal enrichment for CGA, with 12/157 exact C-termini and 14/230 downstream-window hits versus only 1/88,147 internal coding codons at *≥* 40% identity. As shown below, that single internal CGA is aRF1 R123 itself. By comparison, the next-highest score among the remaining 2,338 genomes was an order-of-magnitude weaker background fluctuation of 87.6-fold for CCA in Planctomycetota GCA_964619955.1 (5/417 exact C-termini). Because this one-representative-per-order/family screen targets high-completeness clade-level outliers, sub-order bacterial lineages (*Polyangiaceae, Glycomycetaceae*), lower-completeness Asgard MAGs (JAMOTR01, 77.8% complete), and weaker high-GC candidates (*Conexivisphaera calida*, 62.1% GC) do not emerge as single-genome outliers in Figure 2A.

**Figure 2.**
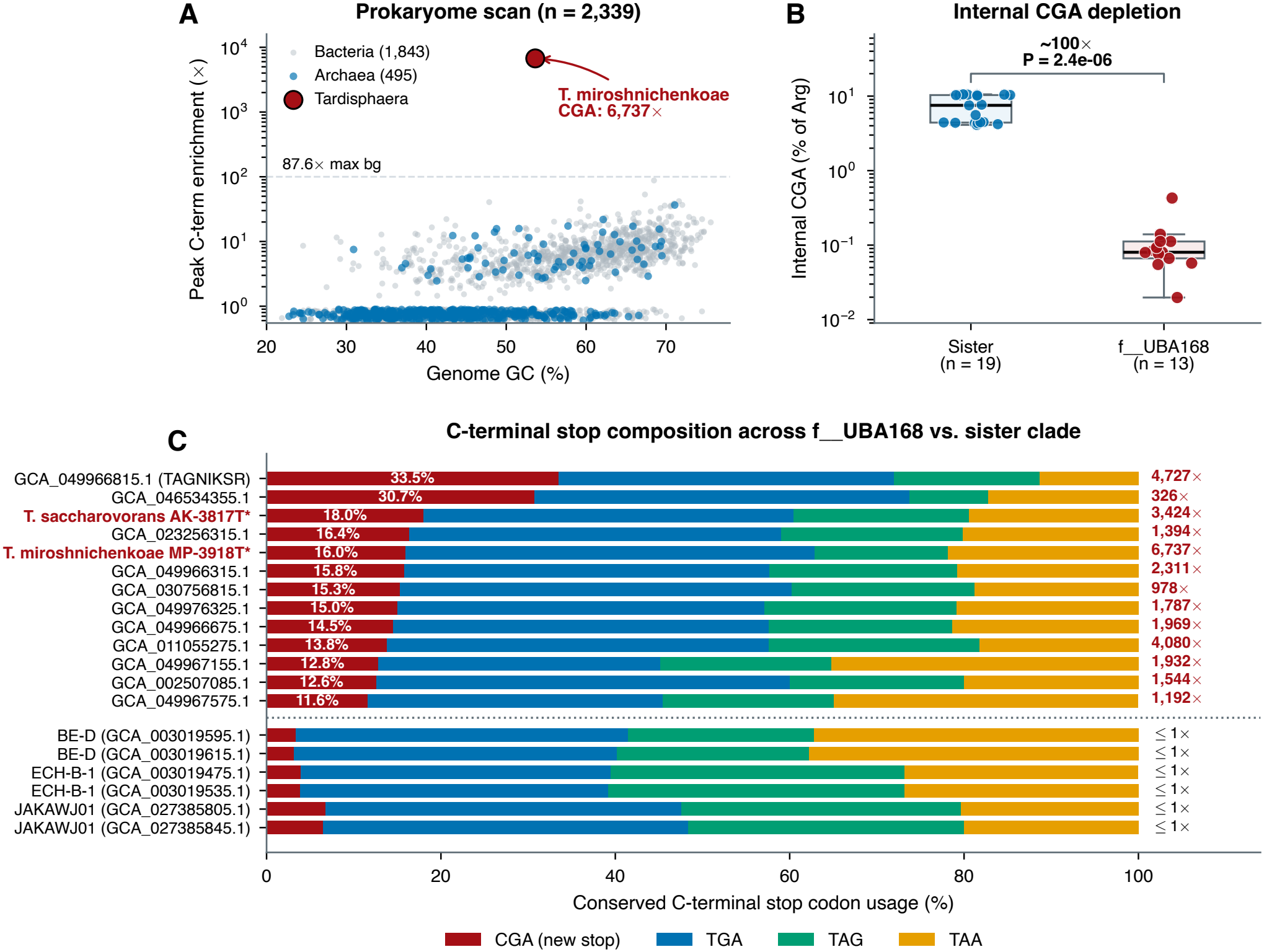
Discovery and clade-wide validation of CGA-to-stop reassignment in f__UBA168 (*Tardisphaera*). **(A)** Peak C-terminal sense-codon stop enrichment across 2,339 high-quality GTDB R232 genomes (1,820 bacterial orders [1,843 genomes] and 494 archaeal families [496 genomes]); *T. miroshnichenkoae* MP-3918^T^ (GCA_050886295.1, 6,737*×*) towers *>* 75*×* above the next-highest background hit (87.6*×*). **(B)** Clade-wide *∼*100-fold depletion of internal CGA (% of arginine codons) in f__UBA168 (*n* = 13) versus sister f__Marsarchaeaceae (*n* = 19; two-sided Mann–Whitney *P* = 2.4 *×* 10^*−*6^). **(C)** Conserved C-terminal stop codon proportions across all 13 f__UBA168 genomes (with peak C-terminal enrichment factors) versus representative sister f__Marsarchaeaceae genomes; asterisks indicate cultivated type strains.

### 2.2 Clade-wide validation across 32 high-quality o__Marsarchaeales genomes

To distinguish a fixed evolutionary genetic code from a strain-specific or assembly artifact, we retrieved all 32 high-quality genomes of order o__Marsarchaeales from GTDB R232 (CheckM1 completeness *≥* 79.8%, excluding 10 lower-completeness MAGs at 39.0%–74.8%). This panel comprises 13 genomes of family f__UBA168 (*Tardisphaeraceae*) across 7 GTDB species and 7 independent BioProjects, including both pure-culture type strains MP-3918^T^ and AK-3817^T^, alongside 19 genomes from four genera and 7 species of the sister family f__Marsarchaeaceae (full accession and BioProject census in Supplementary Table S2).

The phylogenetic boundary between the two families is strictly binary (Figure 2B–C; Table 1). In sister family f__Marsarchaeaceae (43.8%–52.0% GC), CGA behaves as a routine arginine sense codon, accounting for 4.10%– 10.57% of aligned internal arginine codons (median 7.52%, or 422–1,206 internal codons per genome). Across f__UBA168 (46.4%–54.9% GC), internal CGA collapses roughly 100-fold to 0.020%–0.140% of arginine codons in 12 of 13 genomes, and 0.428% in MAG GCA_046534355.1 (two-sided Mann–Whitney *U* = 0, *P* = 2.4 *×* 10^*−*6^). At the same time, CGA surges at conserved gene ends across all 13 f__UBA168 genomes, terminating 11.6%–33.5% of conserved Swiss-Prot-aligned genes with 326-fold to 6,737-fold enrichment (Figure 2C). In the two axenic isolates, CGA terminates 16.0% of conserved genes in *T. miroshnichenkoae* MP-3918^T^ (46/288, 6,737-fold) and 18.0% in *T. saccharovorans* AK-3817^T^ (50/278, 3,424-fold). In MAG GCA_049966815.1, CGA reaches 33.5% of conserved stops (74/221, 4,727-fold), ranking second behind UGA (38.5%) and surpassing UAG (16.7%) and UAA (11.3%) combined. By contrast, none of the 19 sister f__Marsarchaeaceae genomes show C-terminal CGA stop enrichment (scan score 0; background *≤* 1*×*).

**Table 1.** Summary of CGA codon usage, stop enrichment, aRF1 decoding loops, aRF1 R123 codon identity, and tRNA-Arg(UCG) position-37 state across 32 high-quality o__Marsarchaeales genomes. ^*†*^At strict *≥* 40% identity (*≥* 12 aa from ends), CP117708.1 retains 1/88,147 internal CGA codons (aRF1 R123). Sister f__Marsarchaeaceae genomes show no stop enrichment above background (*≤* 1*×*; scan score 0 because internal CGA remains abundant at 4.10%–10.57% of Arg codons).

| **Annotation Metric** | ***T. miroshnichenkoae* MP-3918<sup>T</sup>** | ***T. saccharovorans* AK-3817<sup>T</sup>** |
|  | (GCA_050886295.1; CP117708.1) | (GCA_046635845.1; JAQQXN01) |
|---|---|---|
| Coding CDSs (PGAP Table 11 → 4-stop) | 1,361 → 1,388 | 1,382 → 1,407 |
| Pseudogenes (PGAP → retained genuine) | 24 → 8 | 29 → 10 |
| 3′ readthrough tails trimmed to CGA | 237 (incl. *trpB*, −21 aa) | 262 |
| Chimeric two-gene fusions split across CGA | 11 (→ 22 genes) | 6 (→ 12 genes) |
| 5′ N-terminal over-extensions trimmed past CGA | 10 (incl. *cas2*) | 11 (incl. *sufB*, TGS) |
| “Missing C-terminus” pseudogenes rescued to CGA | 16 (*pth2*, *trpS*, *rfcS*, GH116/53) | 19 (*eIF-5A*, *dph2*, *rfcS*, *xylA*) |
| Explicit INSDC /transl_except (aRF1 R123) | 1 (PQ610_04475: 838655..838657) | 1 (PRZ02_04800: 261837..261839) |
| Total repaired PGAP loci | 275 / 1,385 (19.9%) | 299 / 1,411 (21.2%) |
| Internal stop validation errors (4-stop) | 0 | 0 |
| Swiss-Prot C-term >15 aa overshoot (PGAP → 4-stop) | 45/390 (11.5%) → 25/400 (6.2%) | 39/381 (10.2%) → 19/393 (4.8%) |
| Complete-CDS stop usage (TGA / CGA / TAA / TAG) | 608 / 269 (19.4%) / 264 / 247 | 572 / 290 (20.7%) / 285 / 251 |

### 2.3 Whole-chromosome ORF restoration, poly-T terminators, and operon-boundary evidence

Four orthogonal genomic signatures on the closed circular chromosome of *T. miroshnichenkoae* (CP117708.1, 1.43 Mb) and MAG GCA_049966815.1 establish that CGA operates as a bona fide, context-independent stop codon *in vivo* (Figure 3).

**Figure 3.**
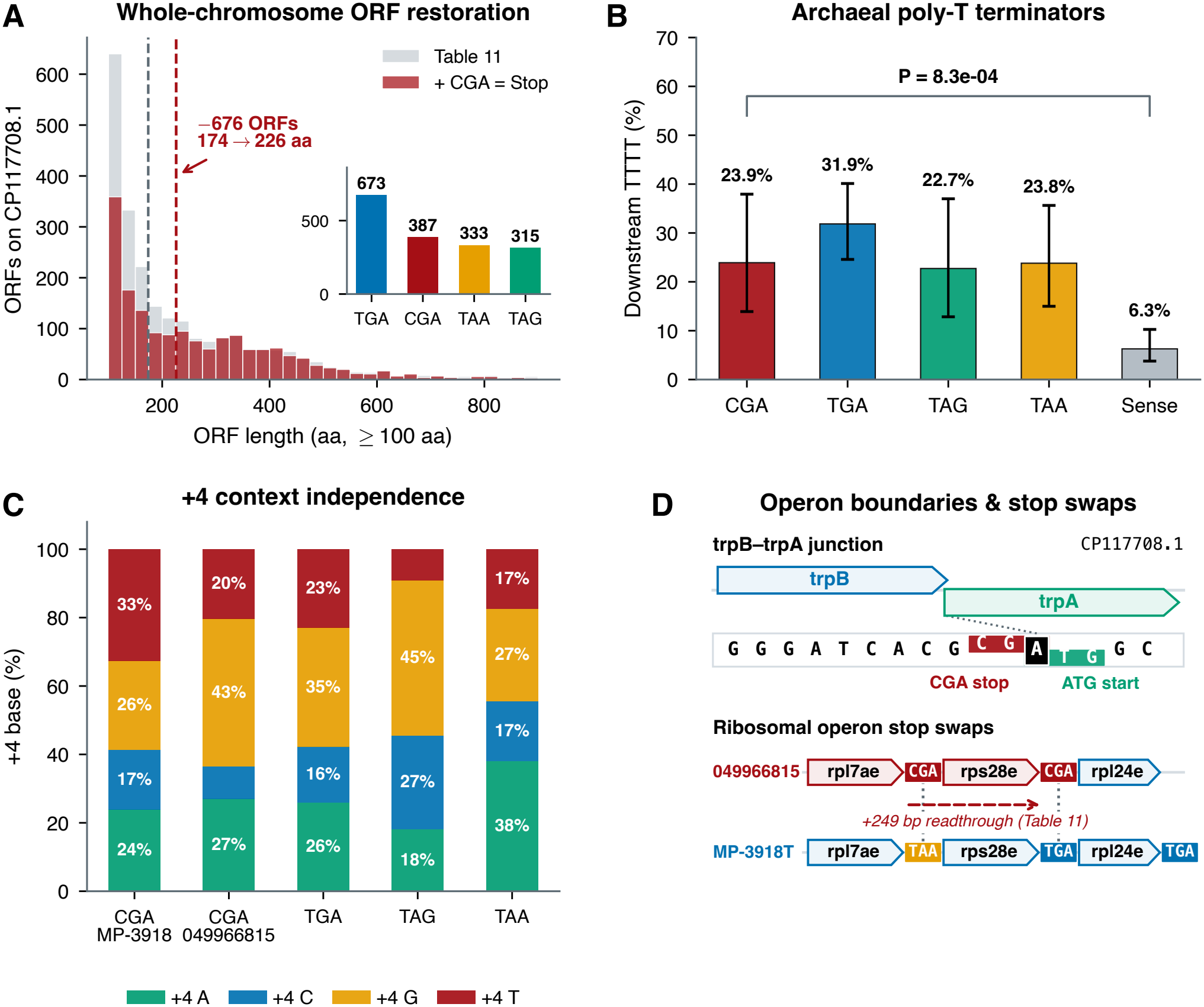
Whole-chromosome, terminator, and operon-boundary proof of CGA termination. **(A)** Length distribution of predicted *≥* 100 aa ORFs across all 6 frames of *T. miroshnichenkoae* (CP117708.1) under standard Table 11 versus Table 11 + CGA = Stop; inset shows stop codon counts across all 1,708 restored ORFs (CGA = 22.7%, #2 stop). **(B)** Archaeal poly-T terminator (TTTT within +30 nt) frequency after conserved CGA stops versus canonical stops and internal sense codons (95% Wilson CIs; Fisher exact *P* = 8.3 *×* 10^*−*4^). **(C)** Downstream +4 base distributions show context-independent CGA termination. **(D)** Locus architecture of the overlapping *trpB*–*trpA* CGATG junction (CP117708.1) and orthologous *rpl7ae*–*rps28e*–*rpl24e* stop swaps (CGA *↔* TAA/TGA).

First, treating CGA as a fourth stop codon restores global open reading frame (ORF) architecture across the chromosome (Figure 3A). If CGA still encoded arginine, declaring it a stop across all six reading frames of CP117708.1 would fragment genes and shorten median ORF length. Instead, adding CGA as a stop eliminates 676 spurious out-of-frame shadow ORFs, reducing ORFs *≥* 100 aa from 2,384 to 1,708 while increasing median ORF length by 52 aa (174 to 226 aa). This increase occurs because genuine coding frames have already purged internal CGA codons, leaving true protein-coding genes intact when CGA is treated as a stop. By contrast, non-coding reading frames still encounter CGA at background frequency, so declaring CGA a stop truncates hundreds of short, spurious shadow ORFs below the 100-aa cutoff and shifts the remaining ORF distribution upward toward true gene lengths. Across all 1,708 restored ORFs, CGA ranks as the second most common stop codon at 22.7% (387/1,708), behind UGA (39.4%) and ahead of both UAA (19.5%) and UAG (18.4%). Under standard NCBI PGAP Table-11 annotation (Prokofeva et al., 2025), conserved CGA-terminated genes read through a median of 14 aa into downstream sequence (*n* = 46), and 20 aa in GCA_049966815.1 (*n* = 71).

Second, canonical archaeal transcription terminators immediately follow CGA stops (Figure 3B). Archaeal RNA polymerase terminates at oligo(T) tracts (TTTT) closely 3^*′*^ of translation stop codons. On CP117708.1, conserved CGA stops are followed by TTTT within +30 nt at 23.9% (11/46), matching canonical UAG (22.7%), UAA (23.8%), and UGA (31.9%). This frequency is nearly fourfold higher than internal mid-gene sense windows at 6.3% (14/223; one-sided Fisher exact *P* = 8.3 *×* 10^*−*4^).

Third, termination at CGA is independent of the downstream +4 nucleotide (Figure 3C). All four bases occur robustly immediately 3^*′*^ of conserved CGA stops in both *T. miroshnichenkoae* and GCA_049966815.1, paralleling canonical UGA (exact base counts in Supplementary Table S2).

Fourth, operon boundaries reveal direct translational coupling and orthologous stop swaps involving CGA (Figure 3D; coordinates in Supplementary Table S2). On CP117708.1, tryptophan synthase subunit *β* (*trpB*, PQ610_01040, 70.9% identity to *Saccharolobus* TRPB1_SACS2) terminates at CGA and overlaps by 1 nt with the ATG start codon of downstream *trpA* (PQ610_01045), forming a canonical translationally coupled CGATG junction analogous to TGATG. Likewise, within the conserved ribosomal protein operon *rpl7ae*–*rps28e*–*rpl24e*, both *rpl7ae* and *rps28e* terminate at CGA in GCA_049966815.1. Under Table 11, *rpl7ae* reads +249 bp straight through *rps28e*, whereas their exact orthologs in *T. miroshnichenkoae* end at canonical TAA and TGA.

### 2.4 Concerted triple-loop remodeling of aRF1 across the conserved decoding pocket

In Archaea and Eukarya, a single omnipotent class-1 release factor (aRF1/eRF1) decodes all three stop codons through three juxtaposed loops in its N-terminal domain (Saito et al., 2010; Kobayashi et al., 2012; Matheisl et al., 2015). The TASNIKS loop recognizes codon position 1 (U1), the GTS loop conformationally senses positions 2 and 3, and the YxCxxxF loop forms the floor of the position-2/3 pocket. Unless noted otherwise, aRF1 residue indices below follow canonical *Aeropyrum pernix* 3AGK numbering, which is offset relative to *T. miroshnichenkoae* PQ610_04475 by +16 in the GTS and TASNIKS loops and +11 in the YxCxxxF loop (for example, R123 corresponds to R112; full numbering map in Supplementary Table S3b).

Comparing aRF1 across all 32 o__Marsarchaeales genomes reveals concerted remodeling of all three decoding loops in 13/13 f__UBA168 genomes versus 0/19 sister f__Marsarchaeaceae genomes (Figure 4A–C). This binary split is highly significant at both the genome level (Fisher exact *P* = 2.9 *×* 10^*−*9^) and the species level (7/7 versus 0/7 GTDB species, *P* = 5.8 *×* 10^*−*4^), consistent with fixation at a single monophyletic family origin. In the GTS loop, ancestral GRGTELIS in all 19 sisters mutates to GRGTEFVS (L34 to F, I35 to V) in all 13 f__UBA168 genomes. Across 463 recovered archaeal aRF1s, 418 recover anchored GTS-equivalent loops, and 10 standard-code DPANN and Asgard genomes carry non-GxGTx F34 variants; within the 215 canonical GxGTx motifs, however, L34 to F occurs only in f__UBA168 (1/215). In the TASNIKS U1-binding loop, ancestral TASNIKSK mutates to TANNIKSR in 12/13 f__UBA168 genomes (S60 to N, K65 to R) and to TAGNIKSR (S60 to G) in GCA_049966815.1, the genome with the highest CGA stop usage at 33.5%. Among 452 archaeal genomes with NIK recovered, N60 occurs in only one other genome (*Hydrothermarchaeum profundi* GCA_002011125.2, which retains wild-type GRGTEL and standard stops; Figure 4C). In the YxCxxxF loop, ancestral YRCDSKFV/YRCDARFV/YRCDSRFV mutates to YRCDSRFY (V129 to Y; human H132) in all 13 f__UBA168 genomes. The paired F34 plus N60/G60 triple-loop architecture is strictly unique across all 463 archaeal genomes screened (Supplementary Table S3a).

**Figure 4.**
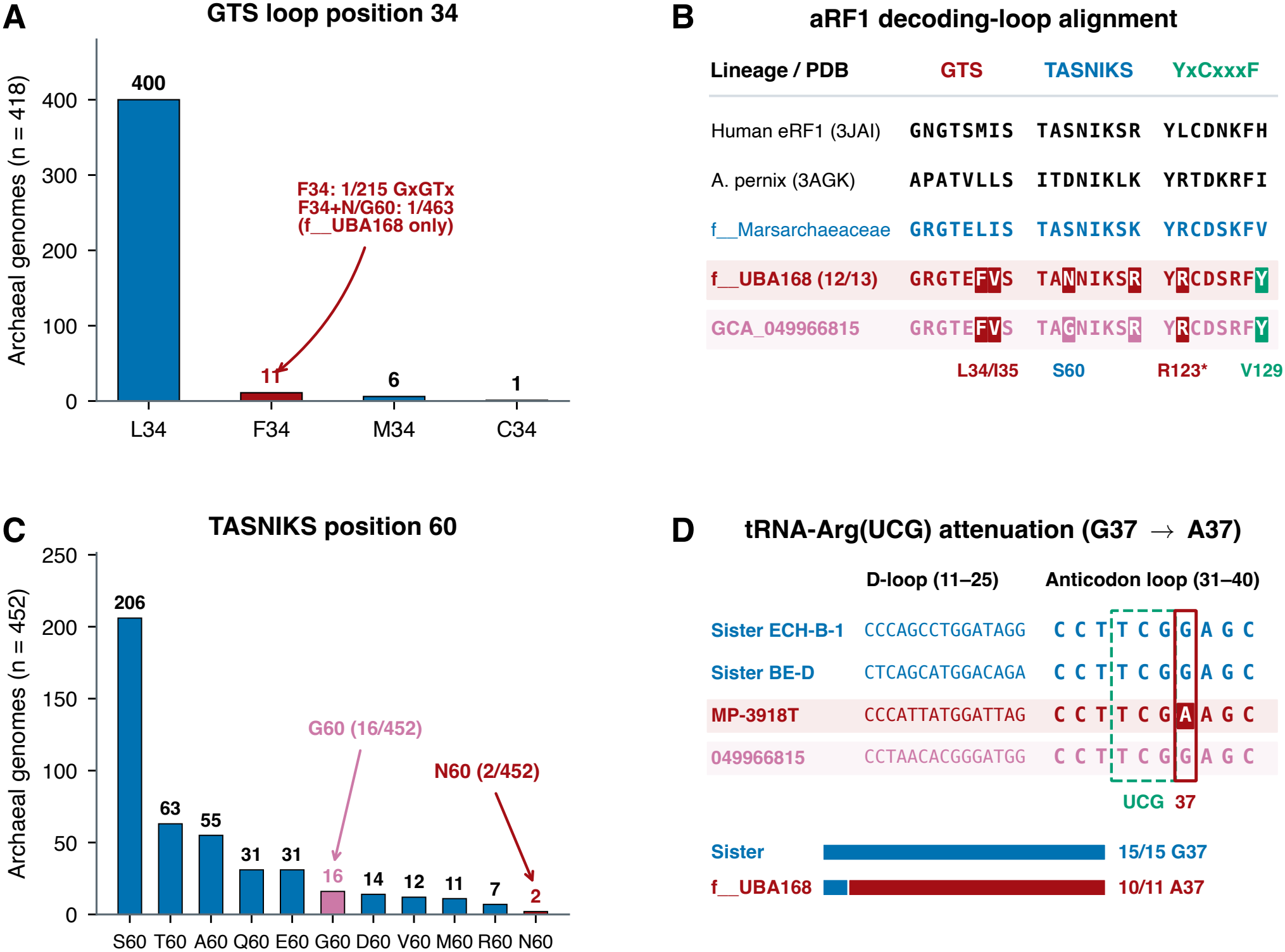
Concerted triple-loop remodeling of aRF1, homology to human eRF1 (3JAI), and tRNA-Arg(UCG) attenuation in f__UBA168. **(A)** GTS-loop position 34 (3AGK L34) across 418 anchored archaeal genomes (from 463 archaeal aRF1s); L34 to F occurs in 1/215 canonical GxGTx motifs (11/418 anchored), while paired F34 + N60/G60 triple-loop remodeling is strictly unique to f__UBA168 (1/463). **(B)** Triple-loop sequence alignment across human eRF1 (3JAI), *A. pernix* (3AGK, ITDNIKLK), sister f__Marsarchaeaceae, and f__UBA168, highlighting concerted remodeling sites (L34/I35, S60, K65, V129) and the locked R123 CGA codon. **(C)** TASNIKS position 60 (3AGK and human numbering; S60) across 452 archaeal genomes (top 11 amino acids plotted, 448/452; L: 2 and K: 2 omitted); N60 occurs in only 2/452 genomes. **(D)** Clade-wide tRNA-Arg(UCG) anticodon-loop (G37 to A37 in 10/11 detected f__UBA168 versus 0/15 sisters; genome *P* = 2.1 *×* 10^*−*6^, species *P* = 0.015) and D-loop remodeling.

Mapping these substitutions onto the 2.10 Å apo crystal structure of *Aeropyrum pernix* aRF1 (PDB: 3AGK; Saito et al., 2010) and the 3.83 Å cryo-EM structure of human eRF1(AAQ) bound to UGA inside the rabbit 80S ribosome (PDB: 3JAI; Brown et al., 2015) shows that the three loops act as a single physically coupled decoding module (Figure 4B; full heavy-atom distances in Supplementary Table S3b). *T. miroshnichenkoae* aRF1 shares 48.1% Domain-1 sequence identity with human eRF1 (62/129 residues), including a nearly identical TASNIKS[K/R] loop, and all three loops superpose to 0.30–1.88 Å C*α* between 3AGK and 3JAI. In 3AGK, GTS L34 packs directly against YxCxxxF residues R123 and F128 (3.52–3.83 Å). In UGA-bound human eRF1 (3JAI), the homologous positions align one-to-one: M34 and I35 (*Tardisphaera* L34 to F, I35 to V) pack at 3.12–3.66 Å against L126, C127, and F131, while C127 directly contacts codon bases G2, A3, and flipped rabbit 18S rRNA A1825 (2.57–3.31 Å). Human H132 (V129 to Y) hydrogen-bonds Y96 and packs against L126 and S36, while S60 (S to N/G) forms the turn backbone spanning T58 and I62 and packs against L72, positioning S60 substitutions to tune backbone geometry around the U1 hydrogen-bond cage. In the 2.50 Å cryo-EM structure of human eRF1 bound to the rabbit 80S ribosome with the preclinical eRF1-degrading molecular glue SRI-41315 (PDB: 8SCB; Coelho et al., 2024), the compound traps eRF1 on the ribosome to trigger ubiquitylation, degradation, and downstream cellular premature-stop readthrough. SRI-41315 wedges into the immediately adjacent GTS–YxCxxxF back-pocket (L37/I38/L124/Y125 and R47, 6.84 Å from L126), confirming that this conserved inter-loop interface acts as an allosterically tunable control point across both archaeal aRF1 and human eRF1.

### 2.5 Retention of tRNA-Arg(GCG) and G37 *→* A37 attenuation of tRNA-Arg(UCG)

Unlike *Polyangiaceae* myxobacteria (Xu, 2026) and Asgard JAMOTR01 (Melnykov, 2026a), which deleted their cognate tRNAs outright, *Tardisphaera* follows a distinct tRNA evolutionary trajectory (Figure 4D). First, decoding of the synonymous arginine codons CGU and CGC remains intact. Although ARAGORN misannotates tRNA-Arg(GCG) as tRNA-Ser(AGA) on CP117708.1, both official NCBI PGAP (locus PQ610_04495) and homology search against the intronic tRNA-Arg(GCG) of GCA_049967155.1 confirm an intact tRNA-Arg(GCG).

Second, tRNA-Arg(UCG), the cognate decoder of CGA, is retained in an attenuated form across 11/13 f__UBA168 assemblies. In 10 of those 11 genomes, tRNA-Arg(UCG) carries a G37-to-A37 substitution immediately 3^*′*^ of the anticodon, compared with 0/15 detected sister f__Marsarchaeaceae genomes (genome Fisher exact *P* = 2.1 *×* 10^*−*6^; species-level 4/5 versus 0/6, *P* = 0.015). This substitution abolishes the conserved Trm5 m^1^G37 methylation site that stabilizes codon–anticodon stacking in the ribosomal A-site, and is accompanied by a conserved D-loop replacement (sequence motifs in Figure 4D and Supplementary Table S2). The sole f__UBA168 genome retaining G37 is GCA_049966815.1, which carries TAGNIKSR and 33.5% CGA stops; instead of A37, it encodes a 3-nt shorter 74-nt tRNA-Arg(UCG) with a shortened variable loop and altered D-loop.

### 2.6 Purifying selection on a sole internal CGA inside single-copy aRF1 (R123) and negative-feedback model

Why does f__UBA168 retain a weakened tRNA-Arg(UCG) while purging CGA from 99.9% of its internal proteome? Three quantitative observations establish that aRF1 itself is the sole conserved target of internal CGA selection across the entire f__UBA168 pangenome (Figure 5).

**Figure 5.**
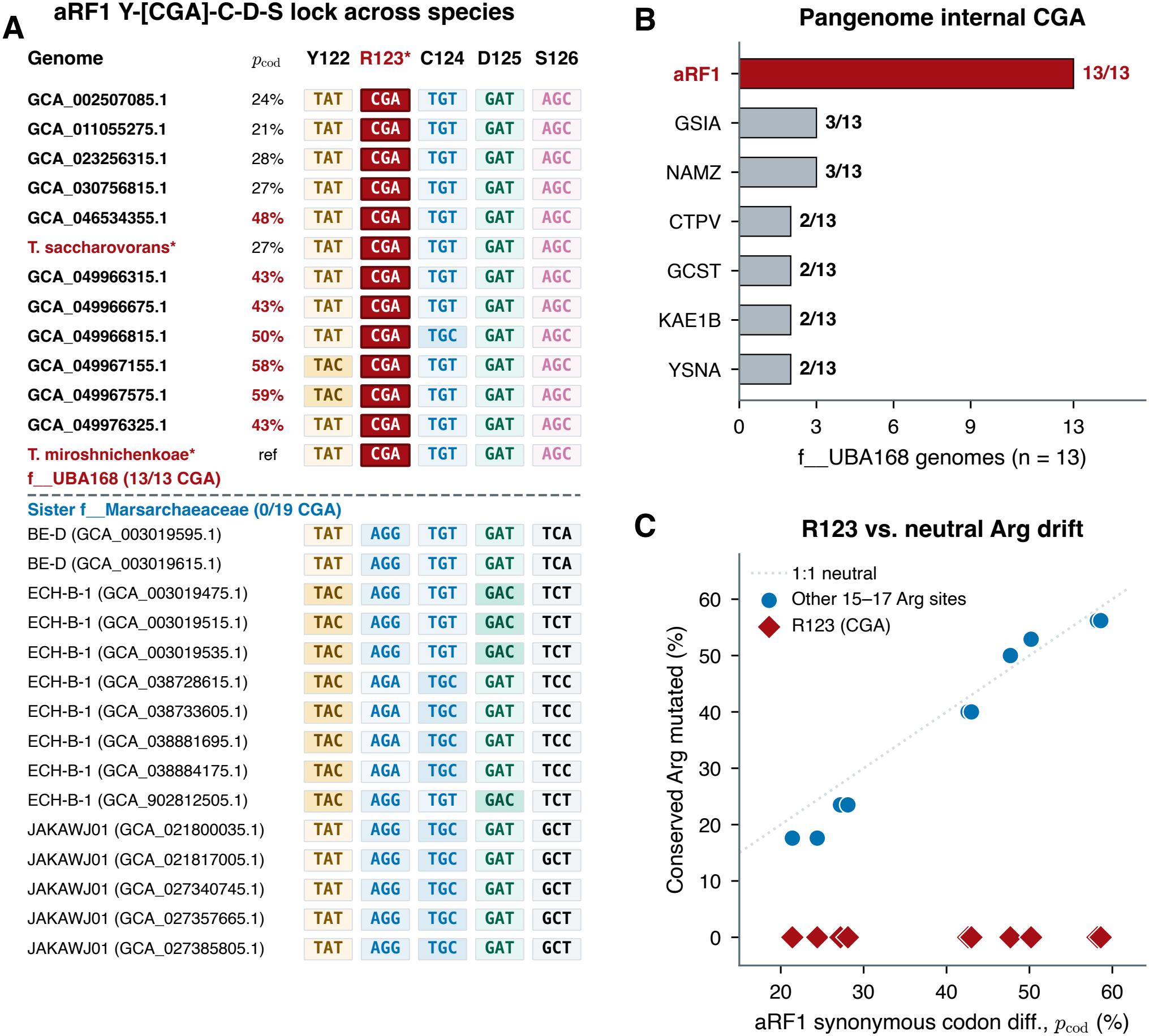
Intense purifying selection on a sole internal CGA inside single-copy aRF1 (R123) across saturated synonymous divergence. **(A)** Codon-level alignment of aRF1 residues 122–126 (Y–R123–C–D–S) across all 13 f__UBA168 genomes (annotated with pairwise aRF1 synonymous codon difference *p*_cod_ versus *T. miroshnichenkoae*, reaching 58.6%; 4-fold *p*_4*D*_ up to 70.9%, *d*_4*D*_ = 2.18) and 15 representative sister f__Marsarchaeaceae genomes (0/19 CGA; genome Fisher *P* = 2.9 *×* 10^*−*9^, species *P* = 5.8 *×* 10^*−*4^). Flanking codons (TAT *↔* TAC, TGT *↔* TGC) drift freely while R123 remains 13/13 locked on CGA. **(B)** Pangenome-wide count of f__UBA168 genomes carrying an internal CGA aligned to a conserved arginine across Swiss-Prot families: aRF1 (13/13) stands completely alone (*≤* 3/13 for all other genes). **(C)** Quantitative test ruling out phylogenetic inertia: across all 12 non-reference f__UBA168 genomes, aRF1’s other 15–17 conserved arginine codons (strictly excluding R123) track overall silent divergence (17.6%–56.2% mutated), whereas R123 remains 0% drifted (13/13 CGA).

First, aRF1 is strictly single-copy and essential. Exhaustive DIAMOND search of CP117708.1 against all 31 Swiss-Prot aRF1/eRF1 homologs (*E ≤* 10^*−*3^) yields a single chromosomal locus, PQ610_04475 (391 aa). Because archaea possess no secondary class-1 release factor, translating ribosomes must read through aRF1’s internal CGA codon at R123 (R112 in PQ610_04475, within the Y-[CGA]-CDS motif) to synthesize the downstream catalytic GGQ motif required for peptide release and cell viability. Across o__Marsarchaeales, R123 is invariant Arg (32/32 genomes), and 76.6% of 432 archaeal genomes likewise encode Arg at this site.

Second, this internal CGA originated *de novo* at the base of f__UBA168 and resists saturated synonymous divergence, ruling out phylogenetic inertia (Figure 5A; Supplementary Table S4a). All 13 f__UBA168 genomes lock aRF1 R123 to CGA, whereas 0/19 sister f__Marsarchaeaceae genomes use CGA there, instead encoding AGG (14/19), AGA (4/19), or CGC (1/19). This split is significant at both the genome level (Fisher exact *P* = 2.9 *×* 10^*−*9^) and species level (*P* = 5.8*×*10^*−*4^). These 13 f__UBA168 genomes span 7 deeply diverged GTDB species rather than clonal replicates. Across the 240-aa conserved core of aRF1, raw synonymous codon difference reaches *p*_cod_ = 21.4%–58.6% relative to *T. miroshnichenkoae*, and 4-fold degenerate divergence reaches *p*_4*D*_ = 26.4%–70.9% (Jukes–Cantor *d*_4*D*_ = 0.33–2.18), reflecting saturated silent divergence across the four deepest lineages. Over the same span, aRF1’s other 15–17 conserved arginine codons drift freely among AGG, AGA, CGC, CGT, and CGG, with 17.6%–56.2% mutated across the 12 non-reference genomes (Figure 5C). Even the codons immediately flanking R123 drift synonymously (Y122: TAT *↔* TAC; C124: TGT *↔* TGC). Preserving an internal stop codon at R123 across saturated silent divergence, when a single silent point mutation would immediately eliminate it, demonstrates continuous purifying selection on the CGA triplet itself.

Third, pangenome-wide screening shows that aRF1 is uniquely targeted, ruling out general cotranslational folding pauses (Figure 5B). Tallying every Swiss-Prot protein family across all 13 f__UBA168 genomes for internal CGA codons aligned to conserved arginines reveals that aRF1 stands alone at 13/13 genomes. No other protein family exceeds 3/13 genomes, and more than 99% have zero internal CGA codons (Supplementary Table S4b). In the high-stringency Swiss-Prot alignment scan of CP117708.1 (*≥* 40% identity), aRF1 R123 is the sole internal CGA among 88,147 aligned codons.

We distinguish what is directly demonstrated by these genomes from the cellular mechanism it implies. Intense purifying selection locking R123 CGA uniquely inside single-copy aRF1 is a direct genomic observation (Figure 5A–C; Supplementary Table S4a,b), whereas intracellular feedback kinetics remain to be measured experimentally and form a constrained, testable model (Figure 1C). By mass-action kinetics, whenever a ribosome translating aRF1 mRNA reaches R123 CGA, intracellular aRF1 and attenuated A37 tRNA-Arg(UCG) physically compete for the same A-site codon. Binding by aRF1 triggers premature termination upstream of the catalytic GGQ domain, whereas decoding by tRNA-Arg(UCG) inserts Arg123 to yield full-length active aRF1. Rising [aRF1] therefore increases self-termination and suppresses further synthesis, whereas falling [aRF1] permits readthrough until homeostasis is restored. Such a circuit would establish an archaeal functional analog distinct from both bacterial RF2 (*prfB*) +1-frameshift autoregulation (Craigen & Caskey, 1986; Baranov et al., 2002) and eukaryotic eRF1 3^*′*^-UTR readthrough-coupled nonsense-mediated decay (Nyikó et al., 2017). Alternative mechanisms—such as near-cognate misincorporation independent of tRNA-Arg(UCG), programmed mRNA editing at R123, or direct sensing of the [tRNA-Arg(UCG)]/[aRF1] ratio—can be cleanly discriminated by RNA-seq and proteomics on pure *T. miroshnichenkoae* MP-3918^T^ cultures.

## 3. Discussion

### 3.1 Evolutionary context across prokaryotic sense-to-stop lineages

There are a variety of independent routes for evolution to have proceeded across both prokaryotic domains that emerge when comparing *Tardisphaera* (f__UBA168) to the other prokaryotic candidates with sense-to-stop recodings reported in 2026. In another archaeal candidate, Asgard archaea JAMOTR01 (Melnykov, 2026a, 2026b), CGA to stop recoding is coupled to deletion of the tRNA-Arg(UCG) and CGG-to-tryptophan recoding, but all representatives of this case remain uncultivated MAGs. Inspection of *C. calida* (GCA_013340765.1), part of *Conexivisphaera* (class *Nitrososphaeria*; Dhillon, 2026), during the 463-genome aRF1 screen performed in this work confirmed the wild-type loops GRGTELIS, TASNIKSD, and YRCDDHFH, which sharply contrast with the triple-loop remodeling observed in *Tardisphaera*. Interestingly, the CGA codon is present at R123 in *C. calida*, and the species belongs to one of the 44/431 archaeal genomes with standard codes that maintain CGA as a normal sense codon at R123. A direct comparison of *C. calida* to *T. miroshnichenkoae* would establish whether *Conexivisphaera* is an intermediate with early ribosome-stalling properties prior to the active release-factor capture seen in *Tardisphaera*. In bacteria, convergent evolution proceeded within RF2 to convert SPF to SPY/SKY and L201 to F/M/V (Xu, 2026; Dhillon, 2026). This occurred across three phyla, expanding the second position recognition from a purine (UGA/UAA) to a pyrimidine (UUA). *Tardisphaera* aRF1 remodeled TASNIKS (S60 to N/G), GTS (L34 to F), and YxCxxxF (V129 to Y) to expand the first position recognition of the archaea/eukarya release factor from U1 (UGA) to C1 (CGA) in an analogous structural shift, though on a completely distinct protein fold.

### 3.2 Kinetic clamping and suppression of off-target termination toxicity

One major consideration when proposing the expansion of release factor specificity (from standard U1 to *Tardisphaera* U1/C1) is the biological challenge of premature termination at the still sense-coding CGN and CNN codons, which could be lethal to the organism. We can resolve this biophysical issue cleanly through analysis of the attenuated tRNA-Arg(UCG) being retained in the genome alongside the sole internal CGA being conserved within aRF1 itself. The joint existence of these two biological phenomena suggests a negative feedback loop that provides a satisfying evolutionary explanation: the concentration of aRF1 is constrained within a narrow kinetic window where termination at C-terminal CGA-STOP is routine, but more promiscuous and haphazard internal termination being triggered by aRF1 is rare. *Tardisphaera* still encodes a separate set of isoaccepting arginine tRNAs for the remaining Arg codons (tRNA-Arg(CCG), (GCG), (UCU), and (CCU)), so the continued retention of tRNA-Arg(UCG) is not strictly necessary to wobble-decode CGG or other sense codons. This additionally reinforces the functional coupling of tRNA-Arg(UCG) to aRF1 R123.

The competition between stop codons terminating translation and the continued addition of amino acids within *Tardisphaera* is not necessarily unique. In fact, it is reflective of the complex mechanistic processes within organisms that operate beyond requiring binary switches of ON-OFF processes. In the *Tardisphaera*-remodeled partition, a skewed kinetic partition where the vast majority of CGA codons are terminated by aRF1 and the remainder are extended by the weakened tRNA-Arg(UCG) results in most proteins that contain a terminal CGA codon terminating cleanly at our re-annotated boundary. There would plausibly be a small portion of proteins that have an arginine added at the terminating codon, resulting in a short C-terminal extension, but this is further constrained by the abundant presence of downstream poly-T terminators of transcription. Additionally, beyond *Tardisphaera*, a basal level of readthrough is expected and a standard feature of even the canonical UAG/UGA/UAA stop codons in yeast, bacterial, and mammalian genomes (Rodnina et al., 2020). Even in archaea, more complicated and competitive regimes of codon decoding exist: in *Methanosarcina*, Pyl-tRNA(CUA) competes with aRF1 for the UAG stop codon across the entire genome (Zhang et al., 2005; Britt et al., 2026). Further, aRF1 is a catalytic factor required at a modest copy number, so economical readthrough at R123 at steady-state is adequate to sustain synthesis of full-length aRF1. This too can automatically scale upward when aRF1 concentration dips due to the autoregulatory aspect. The only f__UBA168 genome with the additional step mutation TANNIKSR to TAGNIKSR with a shorter 74-nt tRNA-Arg(UCG) (by 3 nucleotides) doubles its CGA-STOP usage while maintaining the R123 CGA, making it consistent with active evolutionary tuning of this set point.

### 3.3 Archaeal-to-human eRF1 conservation and broader evolutionary significance

Compared to alternative sense-to-stop recoding machinery observed in bacterial systems, the tools used to terminate translation in *Tardisphaera* are much more similar to those seen in humans (eukaryotic release factor 1; eRF1), both structurally and evolutionarily. The bacterial systems utilize two release factors (RF1/RF2) for their stop recognition, while archaea and eukaryotes share the single all-encompassing aRF1/eRF1 architecture. The bacterial release factors are built on an unrelated fold to eRF1, and so modifications that would be relevant to expanding the specificity of the bacterial RF2 would not have direct relevance or structural counterparts in the human equivalent. The similarities between aRF1 and eRF1 can be seen in the fact that the *T. miroshnichenkoae* release factor has more than 48% sequence identity in Domain-1 with human eRF1, and that it additionally contains an almost-identical TASNIKS[K/R] region (U1-binding loop). We can therefore map the *Tardisphaera* aRF1, though remodeled, onto the human eRF1 with sub-Ångström to 1.88 Ångström backbone agreement.

The *Tardisphaera* aRF1 therefore acts as a natural experiment on how mutations within the relevant regions (most often recognition-position clefts) affect its function, from which we can draw relevant information for the human case. This is especially timely due to the development of therapeutics (such as the preclinical small molecule SRI-41315 molecular glue) targeting eRF1 that aim to modulate the recognition cleft, trying to improve premature-STOP readthrough in human disease. Because about 10% of inherited disease alleles in humans result in premature stops, preclinical small molecule therapeutics such as the SRI-41315 molecular glue target the eukaryotic release factor (Coelho et al., 2024). For a relevant example, we observed that in *Tardisphaera*, there is remodeling along the interface of the GTS–YxCxxxF inter-loop. This region is positioned adjacent to the back-pocket of the SRI-41315 molecular glue (L37/I38/L124/Y125, R47). *Tardisphaera* is uniquely useful in this instance for providing information as to which residue positions are modulatory with regards to first position recognition of the stop codon (retuning U1 to U1/C1) while conserving protein release through preservation of the GGQ motif movement to the peptidyl transferase center. There are therefore hypotheses evolutionarily verified in the archaeal system, though not directly clinically equivalent, that permit further allosteric property understanding within human eRF1. Even further, the existence of *Tardisphaera*’s release factor system provides guidance as to the programmable engineering of release factors within completely synthetic genomes or expanded genetic codes.

There are two broader takeaways from this work. First is that the reassignment from sense to stop does not require deletion of the tRNA that originally supplied an amino acid for that position, nor does it require genome reduction. The archaea in this instance are able to utilize a stable four-stop system through remodeling the release factor alongside attenuation of the relevant tRNA. The second is that many of our automated pipelines for prokaryotic organisms (CheckM, PGAP, Prodigal) assume by default standard genetic codes, which results in the corruption and misannotation of genomes (about 20% of genes within these genomes). This can more specifically result in conserved metabolic subunits being fused together in the annotation and the false downgrading of important translation factors and enzymes to pseudogenes. One fortuitous outcome of the sense-to-stop recoding discovery happening within the *T. miroshnichenkoae* and *T. saccharovorans* species is that they can be cultured as isolates, free from other contaminating organisms. Though the axenic cultures are anaerobic, this is promising for their initial verifiability and eventual use as experimental tools to further understand the autoregulatory and recoding aspects of disease-relevant modifications.

### 3.4 Four-stop genome re-annotation and experimental validation targets

As previously mentioned, incorrect understanding of the genetic code within *Tardisphaera* results in severe misannotation of the relevant genomes. We quantify this through an audit of annotated *T. miroshnichenkoae* MP-3918^T^ (GCA_050886295.1) and *T. saccharovorans* AK-3817^T^ (GCA_046635845.1), where we find distortion across the proteome. There exist incorrectly annotated readthroughs of what is actually an in-frame CGA stop in approximately 20% (258/1,361 in *T. miroshnichenkoae*, 279/1,382 in *T. saccharovorans*) of coding sequences. Additionally, what PGAP annotates as a pseudogene due to a missing C-terminus in fact terminates properly at a downstream CGA, though currently unrecognized, in around 76.2% (16/21) of cases for *T. miroshnichenkoae* and 79.2% (19/24) of those for *T. saccharovorans*. We have corrected these misannotations by generating and providing alongside this work complete annotated genomes including the changelogs and modified genetic code specifications for both species (Supplementary Note S1; Table 2; Supplementary Table S5a,b).

**Table 2.** Community four-stop (TAA/TAG/TGA/CGA) genome re-annotation of official NCBI PGAP Table-11 assemblies for both cultured *Tardisphaera* type strains.

| **Clade / Representative Genome** | **BioProject** | **GC%** | **Int. CGA (%Arg)** | **C-term CGA** | **Enrich.** | **aRF1 GTS / NIKS / YxC** | **R123** | **tRNA37** |
|---|---|---|---|---|---|---|---|---|
| *T. miroshnichenkoae* MP-3918<sup>T</sup> (GCA_050886295.1) | PRJNA931120 | 53.6 | 0.112%<sup>†</sup> | 16.0% (46/288) | 6,737× | GRGTEFVS / TANNIKSR / YRCDSRFY | CGA | A37 |
| *T. saccharovorans* AK-3817<sup>T</sup> (GCA_046635845.1) | PRJNA931120 | 51.9 | 0.080% | 18.0% (50/278) | 3,424× | GRGTEFVS / TANNIKSR / YRCDSRFY | CGA | A37 |
| f__UBA168 (GCA_049966815.1) | PRJNA1227992 | 54.6 | 0.112% | 33.5% (74/221) | 4,727× | GRGTEFVS / TAGNIKSR / YRCDSRFY | CGA | G37 (74 nt) |
| f__UBA168 (GCA_046534355.1) | PRJNA1019763 | 54.9 | 0.428% | 30.7% (82/267) | 326× | GRGTEFVS / TANNIKSR / YRCDSRFY | CGA | n.d. |
| f__UBA168 (9 additional MAGs) | 5 BioProjects | 46.4–53.4 | 0.020–0.140% | 11.6–16.4% | 978–4,080× | GRGTEFVS / TANNIKSR / YRCDSRFY | CGA (9/9) | A37 (8/8) |
| Sister f__Marsarchaeaceae (*n* = 19, 4 genera) | 5 BioProjects | 43.8–52.0 | 4.10–10.57% | bg (≤ 1×) | ≤ 1× | GRGTELIS / TASNIKSK / YRCD[S/A][K/R]FV | 0/19 CGA | G37 (15/15) |

Through our reannotation of these genomes with the four-stop genetic code, we correct 19.9% and 21.2% of *T. miroshnichenkoae* and *T. saccharovorans* loci to have no internal stop errors. This correction halves the C-terminal *>* 15 amino acid overshoot rates (11.5% to 6.2% and 10.2% to 4.8%), and confirms that CGA is prevalent as a stop codon, making it the second most frequent codon for terminating sequences in the proteomes of both species, only behind UGA. The fusions that occurred from the misannotation are also split with our reannotation, which correctly restores what were previously 17 incorrect chimeras into validated enzymes. Corrected enzymes include the transketolase N- and C-terminal subunits (PRZ02_02510), tandem lactate racemases (PQ610_00495), aconitase X and phosphomevalonate dehydratase small subunit (PQ610_04310/PRZ02_04630), cobyric acid synthase combined with adenosylcobinamide-GDP ribazoletransferase (PQ610_01655/PRZ02_01310), and diaminopimelate decarboxylase plus *arsA* (PQ610_05985). We additionally rescue more than 30 pseudogenes that had missing C-termini, which restores essential enzymes such as peptidyl-tRNA hydrolase *pth2* (PQ610_03405), *trpS* (PQ610_05995), translation initiation factor *eIF-5A* (PRZ02_04275), *dph2, rfcS, gcvH, ubiX*, dCTP deaminase, and the polysaccharide-degrading enzymes that are *Tardisphaera*’s hallmark (GH116, GH53, xylose isomerase, sugar isomerases). As we have noted throughout the text, only aRF1 (PQ610_04475 and PRZ02_04800) requires an annotated exception at R123 which we have explicitly annotated.

Though this work is entirely computational, we can rule out genomic artifacts being the driver of these sense-to-stop changes: we put forth reproducible evidence from 7 BioProjects encompassing 13 independent assemblies, including a pure isolate that provided a closed circular chromosome. *T. miroshnichenkoae* and *T. saccharovorans* are able to be cultured axenically (VKM B-3629^T^ and VKM B-3679^T^; Prokofeva et al., 2025), which enables experimentation for validation of our claims, unlike hypotheses on prey-dependent co-cultures or uncultivated MAGs. Unfortunately, though possible to culture in isolation, they require an anaerobic culture setup, which we did not have access to in order to experimentally validate the claims. We encourage validation and further experimentation along two distinct avenues to validate the novel genetic recoding discovered in *Tardisphaera*. First, we propose LC-MS/MS proteomics paired to RNA-seq. This will provide evidence that directly confirms the termination of proteins at CGA C-terminal codons: we have provided a companion target list which includes monoisotopic masses for our 18 prioritized loci (Supplementary Table S6). Additional LC-MS/MS experiments including separate single-protease digests can further establish experimental evidence to corroborate the autoregulatory hypothesis for aRF1. A Glu-C digest will reveal truncated peptides in the form of shorter 15-amino acid peptides and full-length proteins as 33-amino acid peptides across Arg112 (canonical 3AGK R123) by cleaving at glutamate (E). The parallel trypsin digest will cut post-arginine (R) and lysine (K), revealing truncated peptides as ending in tyrosine (Y111) and full-length proteins with a mass shifted up by a single arginine due to cleavage at the inserted Arg112 (Supplementary Table S6). Ribo-seq is a second method that will visualize CGA-based termination and pausing/readthrough of aRF1 R123. Termination being a slower kinetic process than elongation means that our functional CGA stop codons will have spikes in their density at the ribosome A-site, proving active termination in culture, and comparison of footprints upstream to downstream of the internal R123 CGA will evidence the self-termination to readthrough ratio.

## 4. Methods

### Genome panel and alignment-based sense-to-stop scan

Bacterial and archaeal metadata were retrieved from GTDB R232. We compiled a non-redundant panel of 2,339 high-quality genomes covering 1,820 bacterial orders (1,843 genomes) and 494 archaeal families (496 genomes), filtered at GTDB R232 CheckM2 completeness *≥* 85% (minimum 85.05%, falling back to CheckM1 where absent) and contamination *≤* 5%. We also retrieved all 32 high-quality o__Marsarchaeales genomes at CheckM1 completeness *≥* 79.8% out of 42 total in GTDB R232, comprising 13 f__UBA168 and 19 f__Marsarchaeaceae genomes across 7 species each. Because Table S1 reports CheckM2 and Table S2 reports CheckM1, GCA_050886295.1 lists 90.7% in Table S1 and 92.1% in Table S2. Raw contigs were aligned directly against UniProtKB/Swiss-Prot (576,073 reviewed proteins) using DIAMOND v2.2.7 blastx (`-F 15 --query-gencode 11 --range-culling -k 1 --evalue 1e-10`), and strand-corrected codons were extracted via exact BTOP parsing.

### ORF restoration, poly-T terminators, and +4 **context**

Internal codon frequencies were measured across high-confidence alignments (*≥* 40% identity, *≥* 60 aa, excluding 12 aa from ends), with *≥* 35% identity and *≥* 50 aa used for clade-wide arginine comparisons. For internally depleted sense codons (internal rate *<* 0.4%), peak C-terminal stop enrichment was defined as max(enr_exact_, enr_win_). Here enr_exact_ compares exact C-terminal frequency (*≥* 4 hits among *≥* 15 termini) and enr_win_ compares 5-codon downstream window frequency (0–+12 nt past ends lacking a canonical stop; *≥* 6 hits among *≥* 20 window codons) against internal frequency, flooring internal rate at 10^*−*5^ only when zero. Six-frame ORFs (*≥* 100 aa; ATG/GTG/TTG starts) on CP117708.1 were enumerated under Table 11 versus Table 11 + CGA. Downstream poly-T terminators were scored as TTTT within +1 to +30 nt of conserved stops versus mid-gene +30 nt sense windows using one-sided Fisher exact tests and 95% Wilson confidence intervals.

### aRF1 screening, 3D structural mapping, synonymous divergence, and tRNA annotation

All 31 Swiss-Prot ERF1_* (aRF1) proteins were queried against the 496 archaeal genomes via DIAMOND blastx (*E ≤* 10^*−*15^), recovering aRF1 in 463 genomes (418 anchored GTS loops via [LMIVF][YF][IVL][PA], 215 canonical GxGTx GTS loops, 452 NIK loops, and 432 YxCxxxF loops). Heavy-atom distances and Kabsch C*α* loop superpositions were computed from chain A of *A. pernix* aRF1 (PDB: 3AGK; Saito et al., 2010), UGA-bound rabbit 80S–human eRF1(AAQ) (PDB: 3JAI; Brown et al., 2015), and SRI-41315-bound rabbit 80S–human eRF1 (PDB: 8SCB; Coelho et al., 2024). Pairwise aRF1 synonymous divergence across all 13 f__UBA168 genomes was computed over a 240-aa conserved core starting at GRGTEFVS (spanning Domain 1, GGQ, and Domain 2) relative to GCA_050886295.1 as raw synonymous codon difference (*p*_cod_) and 4-fold degenerate divergence (*p*_4*D*_ and Jukes–Cantor *d*_4*D*_), alongside arginine codon drift across the other 15–17 conserved arginine sites excluding R123. Pangenome-wide internal CGA conservation tallied f__UBA168 genomes carrying an internal CGA aligned to a conserved arginine per Swiss-Prot family (*≥* 35% identity, *≥* 50 aa, *≥* 10 aa from ends). tRNAs were annotated with ARAGORN v1.2.41 (`-t -i -w`) and cross-checked against PGAP tRNAscan-SE 2.0.12 calls; statistical tests used `scipy.stats` v1.18.1.

### Community four-stop genome re-annotation and validation

Official NCBI PGAP annotations (genomic.gff and protein.faa) for GCA_050886295.1 and GCA_046635845.1 were retrieved via NCBI Datasets. Using a deterministic pipeline (`reannotate_tardisphaera.py`) that handles circular origin wrap-around (PQ610_00005) and contig-edge GFF3 coding phases, every CDS containing an in-frame CGA was classified into one of four categories: (i) aRF1 R123 with explicit `/transl_except=(pos:…,aa:Arg)` ; (ii) 5^*′*^ N-terminal over-extension trimmed past an upstream CGA (*<* 50 aa, retaining a downstream ORF *≥* 50% of PGAP length or *≥* 30 aa when CGA *<* 25 aa); (iii) chimeric fusion split into *≥* 80-aa ORFs, with downstream proteins annotated by Swiss-Prot DIAMOND blastp (*E ≤* 10^*−*5^); or (iv) 3^*′*^ readthrough tail trimmed to the first CGA. PGAP “missing C-terminus” pseudogenes extending cleanly to a downstream CGA within *≤* 70 codons were rescued and verified for zero internal stops. C-terminal *>* 15 aa overshoot reduction was benchmarked against PGAP protein.faa via Swiss-Prot blastp (*≥* 35% identity, *E ≤* 10^*−*10^, C-terminal coverage *≤* 15 aa).

## Data availability and competing interests

All analysis scripts, summary datasets, vector figures, proposed NCBI genetic-code specification, LC–MS/MS targets, and four-stop genome re-annotations (GFF3/FAA/FFN) are openly available at https://github.com/koppikarp/tardisphaera-cga-stop. The author declares no competing interests.

## Use of AI-assisted tools

Large language model tools (Gemini 4 Neon) were used at the author’s direction for exploratory screening, computational pipeline and figure-script generation, and initial manuscript drafting. The author independently verified all code, underlying datasets, statistical analyses, and scientific claims, and takes full responsibility for the content of the manuscript.

