## Supplemental Information for "Reassignment of the Arginine Codon CGA to a Translation Stop Coupled to Concerted aRF1 Remodeling and Conserved Internal R123 Selection in Cultured Thermoacidophilic Archaea (*Tardisphaera*)"

Pratik Koppikar[1,*] | [1] University of Cambridge, Cambridge, United Kingdom | psk34@cam.ac.uk | ORCID: 0000-0001-5089-5584

Repository, four-stop genome re-annotations (GFF3/FAA/FFN), and source datasets: https://github.com/koppikarp/tardisphaera-cga-stop

#### Contents



- **Supplementary Table S1:** Top 25 prokaryotic genomes from the 2,339-genome GTDB R232 alignment-based sense-to-stop scan (`all_2339_s2stop.tsv`).
- **Supplementary Table S2:** Complete per-genome census of all 32 high-quality `o__Marsarchaeales` genomes (13 `f__UBA168` vs. 19 sister `f__Marsarchaeaceae`; `marsarchaeales_32.tsv`).
- **Supplementary Table S3:** Archaea-wide aRF1 decoding-loop survey across 463 archaeal genomes (`arf1_archaea_summary.json`) and 3D atomic distances across *A. pernix* `3AGK` and rabbit 80S–human eRF1 (`3JAI`, `8SCB`).
- **Supplementary Table S4:** Per-genome aRF1 240-aa core synonymous divergence ($p_{\text{cod}}$, $p_{4D}$, $d_{4D}$) versus locked R123 CGA and pangenome-wide internal CGA counts (`autoreg_proof.json`).
- **Supplementary Table S5:** Complete catalog of all 17 split chimeric two-gene fusions (34 restored genes) and all 35 rescued “missing C-terminus” pseudogenes across both cultured *Tardisphaera* type strains (`reannotation_summary.json`; full 275- and 299-locus PGAP changelogs [286 and 305 rows] archived in `preprint/reannotation/`).
- **Supplementary Table S6:** Complete turnkey LC–MS/MS proteomics target catalog across all 18 prioritized loci in *T. miroshnichenkoae* MP-3918$^T$ (`wetlab_lcms_targets.tsv`).
- **Supplementary Note S1:** Formal proposed NCBI `wprintgc.cgi` / ASN.1 `Genetic-code-table` specification for the four-stop *Tardisphaera* archaeal genetic code (`tardisphaera_genetic_code_table.txt`).

### Supplementary Table S1: Top 25 Hits in the 2,339-Genome GTDB R232 Sense-to-Stop Scan

Ranked by peak C-terminal sense-codon enrichment $\max(\text{enr}_{\text{exact}}, \text{enr}_{\text{win}})$ over internal coding usage across 1,843 bacterial (1,820 orders) and 496 archaeal (494 families) high-quality genomes (GTDB R232 CheckM2 completeness $\geq 85$%, contamination $\leq 5$%, falling back to CheckM1 where CheckM2 is unavailable; full 2,339-row table in `preprint/data/all_2339_s2stop.tsv`). Only internally depleted codons ($< 0.4$% internal rate) are scored, with $\text{enr}_{\text{exact}} = (\text{Exact Term.})/\max(\text{Internal}, 10^{-5})$ requiring $\geq 4$ exact hits and $\text{enr}_{\text{win}} = (\text{Win. Term.})/\max(\text{Internal}, 10^{-5})$ over the 5-codon downstream window (0–+12 nt past aligned ends lacking a canonical stop) requiring $\geq 6$ hits. Superscript [w] marks the 8 background rows where $\text{enr}_{\text{win}} > \text{enr}_{\text{exact}}$.

| Rank | Assembly | Domain | GC% | CM2% | Codon | Exact Term. | Win. Term. | Internal | Peak Enrich. | GTDB R232 Taxonomy |
|---:|---|---|---:|---:|---|---|---|---:|---:|---|
| 1 | **GCA_050886295.1** | Archaea | 53.6 | 90.7 | CGA | 12/157 | 14/230 | 1/88,147 | **6,737.4**× | Thermoproteota; UBA168 |
| 2 | GCA_964619955.1 | Bacteria | 68.5 | 95.3 | CCA | 5/417 | 3/495 | 37/270,456 | 87.65× | Planctomycetota; JACPRB01; JACQFK01 |
| 3 | GCA_008065095.1 | Bacteria | 67.4 | 99.5 | AGA | 4/382 | 1/405 | 49/248,996 | 53.21× | Planctomycetota; Gemmataceae; Gemmata |
| 4 | GCA_029210625.1 | Bacteria | 71.6 | 98.0 | AGA | 4/500 | 0/580 | 59/309,510 | 41.97× | Myxococcota; SLRQ01; JARGFU01 |
| 5 | GCA_016700415.1 | Bacteria | 59.3 | 100.0 | AGA | 1/365 | 6/290 | 94/188,945 | 41.59×[w] | Bacteroidota; PHOS-HE28 |
| 6 | GCA_002436405.1 | Bacteria | 47.9 | 91.2 | ATA | 4/267 | 1/285 | 58/157,070 | 40.57× | Pseudomonadota; UBA6503 |
| 7 | GCA_964494475.1 | Bacteria | 71.0 | 95.5 | TCA | 4/400 | 3/440 | 65/251,418 | 38.68× | Myxococcota_A; CAZBRS01 |
| 8 | GCA_000737325.2 | Bacteria | 72.0 | 100.0 | TCA | 4/508 | 2/575 | 66/307,640 | 36.70× | Myxococcota_A; Sandaracinaceae; Sandaracinus |
| 9 | GCA_034667685.1 | Archaea | 71.1 | 99.0 | CGA | 7/325 | 3/370 | 101/171,445 | 36.56× | Thermoplasmatota; JAJPHT01 |
| 10 | GCA_040902485.1 | Bacteria | 70.6 | 94.7 | AGA | 4/565 | 6/645 | 90/348,137 | 35.98×[w] | Myxococcota_A; SZUA-336; VGRW01 |
| 11 | GCA_016212085.1 | Bacteria | 69.8 | 99.2 | CCA | 8/461 | 5/420 | 126/260,394 | 35.86× | Nitrospirota; JACRHL01 |
| 12 | GCA_902809825.1 | Bacteria | 70.6 | 100.0 | AGG | 2/358 | 10/495 | 119/204,357 | 34.69×[w] | Bacillota; R501; Hydrogenisulfobacillus |
| 13 | GCA_965242595.1 | Bacteria | 69.3 | 100.0 | TCA | 4/471 | 2/530 | 68/262,766 | 32.82× | Pseudomonadota; SP197 |
| 14 | GCA_965229645.1 | Bacteria | 59.2 | 98.1 | AGA | 4/436 | 6/335 | 137/243,724 | 31.86×[w] | Pseudomonadota; UBA7985; CAXQZM01 |
| 15 | GCA_016869515.1 | Bacteria | 68.1 | 97.1 | TCA | 4/734 | 2/500 | 73/390,675 | 29.16× | Pseudomonadota; VGDZ01 |
| 16 | GCA_965204235.1 | Bacteria | 66.6 | 99.5 | TCA | 4/403 | 4/485 | 79/221,045 | 27.77× | Desulfobacterota; JAJDTQ01 |
| 17 | GCA_027021705.1 | Bacteria | 66.0 | 94.9 | AGA | 4/523 | 7/780 | 101/304,595 | 27.06×[w] | Chloroflexota; S140-20 |
| 18 | GCA_004001245.1 | Bacteria | 64.0 | 100.0 | AGA | 4/703 | 2/445 | 72/332,919 | 26.31× | Pseudomonadota; Thiohalomonadaceae; Sulfurivermis |
| 19 | GCA_000092205.1 | Bacteria | 60.3 | 100.0 | AGA | 2/432 | 7/300 | 228/239,808 | 24.54×[w] | Desulfobacterota; Desulfurivibrionaceae; Desulfurivibrio |
| 20 | GCA_964372275.1 | Bacteria | 70.3 | 94.6 | AGA | 4/446 | 0/640 | 101/274,133 | 24.34× | CAYJRR01; CAYJRR01 |
| 21 | GCA_963814355.1 | Bacteria | 70.6 | 98.4 | AGA | 0/694 | 6/805 | 117/378,931 | 24.14×[w] | Actinomycetota; JADGOV01 |
| 22 | GCA_900105175.1 | Bacteria | 72.9 | 100.0 | CCA | 6/721 | 10/590 | 278/392,238 | 23.91×[w] | Actinomycetota; Jiangellaceae; Jiangella |
| 23 | GCA_043803805.1 | Bacteria | 62.5 | 91.8 | AGA | 5/333 | 5/410 | 143/223,426 | 23.46× | Planctomycetota; JAZDJP01 |
| 24 | GCA_900112605.1 | Bacteria | 69.1 | 100.0 | TCA | 4/682 | 4/566 | 86/335,937 | 22.91× | Pseudomonadota; Thiohalospiraceae; Thiohalospira |
| 25 | GCA_037439485.1 | Bacteria | 65.9 | 88.3 | TCT | 5/332 | 1/375 | 137/204,590 | 22.49× | Planctomycetota; DATKVD01; JBBIVY01 |

### Supplementary Table S2: Complete Census of All 32 High-Quality `o__Marsarchaeales` Genomes

All 13 `f__UBA168` (*Tardisphaeraceae*, 7 GTDB species, 7 BioProjects) and all 19 sister `f__Marsarchaeaceae` genomes (7 GTDB species, 4 genera, 5 BioProjects; GTDB R232 CheckM1 completeness $\geq 79.8$%; note that `GCA_050886295.1` is 92.1% by CheckM1 here vs. 90.7% by CheckM2 in Table S1). C-term CGA gives conserved Swiss-Prot C-terminal usage ($\pm 2$ codons, matching main Table 1 and Fig. 2C) alongside peak C-terminal enrichment ($\leq 1\times$ denotes scan score 0 / no enrichment above internal sense usage). Loops list `GTS/TASNIKS/YxCxxxF`.

| Assembly | Family | GTDB Species / Strain | BioProject | CM1% | GC% | Int. CGA | C-term CGA | Enrich. | aRF1 Loops (GTS/NIKS/YxC) | R123 | tRNA37 |
|---|---|---|---|---|---|---|---|---|---|---|---|
| GCA_050886295.1 | f__UBA168 | *T. miroshnichenkoae* MP-3918$^T$ | PRJNA931120 | 92.1 | 53.6 | 0.112% | 16.0% (46/288) | 6,737$\times$ | GRGTEFVS/TANNIKSR/YRCDSRFY | CGA | A37 |
| GCA_046635845.1 | f__UBA168 | *T. saccharovorans* AK-3817$^T$ (sp011055275) | PRJNA931120 | 91.4 | 51.9 | 0.080% | 18.0% (50/278) | 3,424$\times$ | GRGTEFVS/TANNIKSR/YRCDSRFY | CGA | A37 |
| GCA_049966815.1 | f__UBA168 | UBA168 sp023256295 | PRJNA1227992 | 87.3 | 54.6 | 0.112% | 33.5% (74/221) | 4,727$\times$ | GRGTEFVS/TAGNIKSR/YRCDSRFY | CGA | G37 (74 nt) |
| GCA_046534355.1 | f__UBA168 | UBA168 sp046534355 | PRJNA1019763 | 88.2 | 54.9 | 0.428% | 30.7% (82/267) | 326$\times$ | GRGTEFVS/TANNIKSR/YRCDSRFY | CGA | n.d. |
| GCA_023256315.1 | f__UBA168 | UBA168 sp011055275 | PRJNA419239 | 88.5 | 51.3 | 0.080% | 16.4% (48/293) | 1,394$\times$ | GRGTEFVS/TANNIKSR/YRCDSRFY | CGA | A37 |
| GCA_049966315.1 | f__UBA168 | UBA168 sp049976325 | PRJNA1227992 | 91.7 | 50.1 | 0.066% | 15.8% (44/279) | 2,311$\times$ | GRGTEFVS/TANNIKSR/YRCDSRFY | CGA | A37 |
| GCA_030756815.1 | f__UBA168 | UBA168 sp011055275 | PRJNA1002483 | 87.6 | 51.6 | 0.140% | 15.3% (44/287) | 978$\times$ | GRGTEFVS/TANNIKSR/YRCDSRFY | CGA | A37 |
| GCA_049976325.1 | f__UBA168 | UBA168 sp049976325 | PRJNA1227992 | 92.7 | 50.0 | 0.055% | 15.0% (41/273) | 1,787$\times$ | GRGTEFVS/TANNIKSR/YRCDSRFY | CGA | A37 |
| GCA_049966675.1 | f__UBA168 | UBA168 sp049976325 | PRJNA1227992 | 91.7 | 49.5 | 0.057% | 14.5% (38/262) | 1,969$\times$ | GRGTEFVS/TANNIKSR/YRCDSRFY | CGA | A37 |
| GCA_011055275.1 | f__UBA168 | UBA168 sp011055275 | PRJNA480137 | 79.8 | 51.0 | 0.020% | 13.8% (28/203) | 4,080$\times$ | GRGTEFVS/TANNIKSR/YRCDSRFY | CGA | A37 |
| GCA_049967155.1 | f__UBA168 | UBA168 sp023256375 | PRJNA1227992 | 93.2 | 46.7 | 0.076% | 12.8% (36/281) | 1,932$\times$ | GRGTEFVS/TANNIKSR/YRCDSRFY | CGA | A37 |
| GCA_002507085.1 | f__UBA168 | UBA168 sp002507085 | PRJNA348753 | 88.4 | 53.4 | 0.085% | 12.6% (29/230) | 1,544$\times$ | GRGTEFVS/TANNIKSR/YRCDSRFY | CGA | n.d. |
| GCA_049967575.1 | f__UBA168 | UBA168 sp023256375 | PRJNA1227992 | 93.2 | 46.4 | 0.093% | 11.6% (32/275) | 1,192$\times$ | GRGTEFVS/TANNIKSR/YRCDSRFY | CGA | A37 |
| GCA_003019595.1 | f__Marsarch. | BE-D sp003019595 | PRJNA362583 | 95.6 | 43.8 | 7.520% | 3.4% (15/446) | $\leq 1\times$ | GRGTELIS/TASNIKSK/YRCDSKFV | AGG | G37 |
| GCA_003019615.1 | f__Marsarch. | BE-D sp003019595 | PRJNA362583 | 87.2 | 44.2 | 7.670% | 3.1% (13/418) | $\leq 1\times$ | GRGTELIS/TASNIKSK/YRCDSKFV | AGG | G37 |
| GCA_003019475.1 | f__Marsarch. | ECH-B-1 sp003019535 | PRJNA362583 | 99.1 | 50.0 | 4.431% | 3.9% (18/459) | $\leq 1\times$ | GRGTELIS/TASNIKSK/YRCDSKFV | AGG | G37 |
| GCA_003019515.1 | f__Marsarch. | ECH-B-1 sp003019535 | PRJNA362583 | 98.8 | 49.9 | 4.388% | 3.9% (18/466) | $\leq 1\times$ | GRGTELIS/TASNIKSK/YRCDSKFV | AGG | G37 |
| GCA_003019535.1 | f__Marsarch. | ECH-B-1 sp003019535 | PRJNA362583 | 99.1 | 49.8 | 4.485% | 3.8% (18/470) | $\leq 1\times$ | GRGTELIS/TASNIKSK/YRCDSKFV | AGG | G37 |
| GCA_038728615.1 | f__Marsarch. | ECH-B-1 sp038884175 | PRJNA544494 | 92.5 | 49.1 | 4.329% | 3.6% (14/387) | $\leq 1\times$ | GRGTELIS/TASNIKSK/YRCDSKFV | AGA | G37 |
| GCA_038733605.1 | f__Marsarch. | ECH-B-1 sp038884175 | PRJNA544494 | 87.4 | 49.3 | 4.105% | 3.1% (13/415) | $\leq 1\times$ | GRGTELIS/TASNIKSK/YRCDSKFV | AGA | G37 |
| GCA_038881695.1 | f__Marsarch. | ECH-B-1 sp038884175 | PRJNA544494 | 93.9 | 49.3 | 4.204% | 3.3% (13/392) | $\leq 1\times$ | GRGTELIS/TASNIKSK/YRCDSKFV | AGA | G37 |
| GCA_038884175.1 | f__Marsarch. | ECH-B-1 sp038884175 | PRJNA544494 | 86.5 | 49.2 | 4.328% | 2.3% (9/388) | $\leq 1\times$ | GRGTELIS/TASNIKSK/YRCDSKFV | AGA | n.d. |
| GCA_902812505.1 | f__Marsarch. | ECH-B-1 sp902812505 | PRJEB36447 | 91.6 | 49.1 | 4.464% | 3.5% (11/316) | $\leq 1\times$ | GRGTELIS/TASNIKSK/YRCDSKFV | AGG | n.d. |
| GCA_021800035.1 | f__Marsarch. | JAKAWJ01 sp021800035 | PRJNA666025 | 92.2 | 51.6 | 10.342% | 6.2% (23/369) | $\leq 1\times$ | GRGTELIS/TASNIKSK/YRCDARFV | AGG | n.d. |
| GCA_021817005.1 | f__Marsarch. | JAKAWJ01 sp021817005 | PRJNA666025 | 89.5 | 51.6 | 10.449% | 6.5% (23/352) | $\leq 1\times$ | GRGTELIS/TASNIKSK/YRCDARFV | AGG | G37 |
| GCA_027340745.1 | f__Marsarch. | JAKAWJ01 sp021800035 | PRJNA834572 | 92.3 | 51.6 | 10.251% | 7.0% (26/372) | $\leq 1\times$ | GRGTELIS/TASNIKSK/YRCDARFV | AGG | G37 |
| GCA_027357665.1 | f__Marsarch. | JAKAWJ01 sp021817005 | PRJNA834572 | 92.3 | 52.0 | 10.431% | 6.2% (21/336) | $\leq 1\times$ | GRGTELIS/TASNIKSK/YRCDARFV | AGG | n.d. |
| GCA_027385805.1 | f__Marsarch. | JAKAWJ01 sp021800035 | PRJNA834572 | 93.2 | 51.7 | 10.155% | 6.8% (25/368) | $\leq 1\times$ | GRGTELIS/TASNIKSK/YRCDARFV | AGG | G37 |
| GCA_027385835.1 | f__Marsarch. | JAKAWJ01 sp021800035 | PRJNA834572 | 83.4 | 51.3 | 10.567% | 6.1% (19/311) | $\leq 1\times$ | GRGTELIS/TASNIKSK/YRCDARFV | AGG | G37 |
| GCA_027385845.1 | f__Marsarch. | JAKAWJ01 sp021800035 | PRJNA834572 | 92.8 | 51.5 | 10.318% | 6.5% (24/370) | $\leq 1\times$ | GRGTELIS/TASNIKSK/YRCDARFV | AGG | G37 |
| GCA_027385875.1 | f__Marsarch. | JAKAWJ01 sp021817005 | PRJNA834572 | 90.4 | 51.7 | 10.460% | 6.6% (24/366) | $\leq 1\times$ | GRGTELIS/TASNIKSK/YRCDARFV | AGG | G37 |
| GCA_038883995.1 | f__Marsarch. | JAMDBQ01 sp038883995 | PRJNA544494 | 81.8 | 51.8 | 5.574% | 3.7% (11/296) | $\leq 1\times$ | GRGTELIS/TASNIKSK/YRCDSRFV | CGC | G37 |

**Reference locus coordinates and sequence motifs:** *T. miroshnichenkoae* `CP117708.1` (1,429,880 bp): *trpB* (`PQ610_01040`, 231,411–232,655 bp, frame $+3$, 70.9% id to `TRPB1_SACS2`, ending `...GAG GGG ATC ACG CGA`) overlaps *trpA* (`PQ610_01045`, 232,655–233,395 bp, frame $+2$) at position 232,655 (`CGATG`); *rpl7ae–rps28e–rpl24e* at `CP117708.1`:952,763–953,570 vs. `GCA_049966815.1` `JBMFTX010000001.1`:146,563–147,359 (Table-11 readthrough $+249$ bp / 83 codons, overlapping 228 bp through *rps28e*); single-copy aRF1 (`PQ610_04475`, 838,322–839,497 bp, 391 aa, DIAMOND $E = 1.1 \times 10^{-93}$); intact tRNA-Arg(GCG) (`PQ610_04495`, 841,359–841,448 bp). Downstream $+4$ base counts after conserved CGA stops: `CP117708.1` A: 11, C: 8, G: 12, T: 15 (UGA: A: 35, C: 22, G: 47, T: 31); `GCA_049966815.1` A: 20, C: 7, G: 32, T: 15. Conserved tRNA-Arg(UCG) motifs in `f__UBA168`: anticodon loop `CTTCGG` $\rightarrow$ `CTTCGA` (10/11), D-loop `GCCTGGAT` $\rightarrow$ `TTATGGAT`; 74-nt `GCA_049966815.1` copy carries variable loop `TCAA` and D-loop `AACACGG` (vs. 77 nt in other un-introned assemblies; 96-nt intronic copy in `GCA_049967155.1`).

### Supplementary Table S3: Archaea-Wide aRF1 Decoding-Loop Census and 3D Structural Distances

**Table S3a.** Residue and codon distributions across all 463 archaeal aRF1 homologs recovered from 496 GTDB R232 archaeal genomes (494 families; `preprint/data/arf1_archaea_summary.json`).

| Feature / Loop Position | Sample | Observed Distribution Across Archaeal Genomes |
| --- | --- | --- |
| Archaeal genomes screened / aRF1 recovered | 496 / 463 (93.3%) | All 496 GTDB R232 archaeal genomes (494 families) |
| Canonical GxGTx GTS loop pos. 34 (3AGK L34) | n = 215 | L: 211, M: 3, F: 1 (F34 = f__UBA168 only) |
| All anchored GTS loops pos. 34 (3AGK L34) | n = 418 | L: 400, F: 11, M: 6, C: 1 (10 non-GxGTx DPANN/Asgard F34) |
| TASNIKS loop pos. 60 (3AGK/eRF1 S60) | n = 452 | S: 206, T: 63, A: 55, E: 31, Q: 31, G: 16, D: 14, V: 12, M: 11, R: 7, K: 2, L: 2, N: 2 |
| YxCxxxF loop pos. 129 (3AGK V129 / eRF1 H132) | n = 432 | V: 121, Y: 74, H: 71, F: 46, L: 37, I: 25, E: 17, Q: 11, K: 10, D: 5, other (6): 15 |
| aRF1 R123 codon across archaeal genomes | n = 432 | AGG: 96, AGA: 85, CGC: 56, CGA: 45, CAC: 33, TGG: 32, CGG: 26, CGT: 23, CAT: 11, AAA: 4, other (15): 21 |
| Paired F34 + N60/G60 triple-loop remodeling | 1 / 463 | **Strictly unique to f__UBA168 (*Tardisphaera*)** |

**Table S3b.** Exact inter-loop and decoding-cleft heavy-atom distances measured in apo *A. pernix* aRF1 (PDB `3AGK`), UGA-bound rabbit (*Oryctolagus cuniculus*) 80S–human eRF1(AAQ) (PDB `3JAI`), and SRI-41315-bound rabbit 80S–human eRF1 (PDB `8SCB`). Backbone C$\alpha$ superposition of all three loops between `3AGK` and `3JAI` agrees to 0.30–1.88 Å; *T. miroshnichenkoae* aRF1 shares 48.1% Domain-1 identity (62/129) with human eRF1. Residue-numbering correspondence between `3AGK` and *T. miroshnichenkoae* `PQ610_04475`: GTS 29–36 = 13–20 (F34 = F18), TASNIKS 58–65 = 42–49 (N60 = N44), YxCxxxF 122–129 = 111–118 (R123 = R112, Y129 = Y118), and catalytic GGQ = 180–182 in `3AGK` (169–171 in `PQ610_04475`; 183–185 in human eRF1).

| Structure (PDB, Res.) | Contact / Module | Measured Distance(s) | Functional Relevance |
| --- | --- | --- | --- |
| Apo *A. pernix* aRF1 (3AGK, 2.10 Å) | GTS L34 – YxCxxxF R123 / F128 / I129 | Min heavy: 3.52 / 3.83 / 6.09 Å | Direct inter-loop hydrophobic packing |
| UGA-bound rabbit 80S–human eRF1(AAQ) (3JAI, 3.83 Å) | GTS M34/I35 – YxCxxxF L126/C127/F131 | M34–L126: 3.12 Å; I35–C127: 3.12 Å; M34–F131: 3.30 Å; I35–L126: 3.33 Å; M34–C127: 3.66 Å | Homologous to *Tardisphaera* L34$\rightarrow$F, I35$\rightarrow$V |
| UGA-bound rabbit 80S–human eRF1(AAQ) (3JAI, 3.83 Å) | YxCxxxF C127 – mRNA G2/A3 & rabbit 18S A1825 | G2: 3.25 Å; A3: 3.31 Å; A1825: 2.57 Å | Direct stop-codon position-2/3 readout |
| UGA-bound rabbit 80S–human eRF1(AAQ) (3JAI, 3.83 Å) | YxCxxxF H132 – Y96 / L126 / S36 | Y96 H-bond: 2.52 Å; L126: 3.32 Å; S36: 3.42 Å | Homologous to *Tardisphaera* V129$\rightarrow$Y |
| UGA-bound rabbit 80S–human eRF1(AAQ) (3JAI, 3.83 Å) | TASNIKS S60 turn & U1 H-bond cage | S60 N–T58 O: 2.70 Å; S60 C–I62 N: 3.46 Å; S60–L72 CD1: 3.78 Å; K63 NZ–U1 O4: 2.66 Å; I62 N–U1 O2: 2.70 Å; N61 ND2–U1 O4$'$: 2.63 Å | Homologous to *Tardisphaera* S60$\rightarrow$N/G |
| SRI-41315 rabbit 80S–human eRF1 (8SCB, 2.50 Å) | Glue back-pocket vs. GTS–YxCxxxF cleft | L37/I38/L124/Y125: 3.07–3.52 Å; R47: 2.94 Å; 6.84 Å to L126; 7.73 Å to I35 | Preclinical eRF1-degrader glue pocket immediately adjacent |

### Supplementary Table S4: Purifying Selection on aRF1 R123 CGA Across Saturated Divergence

**Table S4a.** Pairwise synonymous divergence across the 240-aa conserved aRF1 core relative to *T. miroshnichenkoae* MP-3918$^T$ (`GCA_050886295.1`), neutral drift across aRF1's other 15–17 conserved arginine codons (strictly excluding R123), and flanking Y122–**R123**–C124–D125–S126 codons across all 13 `f__UBA168` genomes.

| Assembly | GTDB Species / Strain | $p_{\textbf{cod}}$ (diff/tot) | $p_{4D}$ (diff/tot) | $d_{4D}$ (JC) | Other Arg Drift | Y122–R123–C124–D125–S126 |
| --- | --- | --- | --- | --- | --- | --- |
| GCA_050886295.1 | *T. miroshnichenkoae* (ref) | ref (0/239) | ref (0/115) | 0.000 | 0.0% (0/17) | TAT–**CGA**–TGT–GAT–AGC |
| GCA_011055275.1 | UBA168 sp011055275 | 21.4% (50/234) | 26.4% (29/110) | 0.325 | 17.6% (3/17) | TAT–**CGA**–TGT–GAT–AGC |
| GCA_002507085.1 | UBA168 sp002507085 | 24.4% (57/234) | 29.2% (33/113) | 0.370 | 17.6% (3/17) | TAT–**CGA**–TGT–GAT–AGC |
| GCA_030756815.1 | UBA168 sp011055275 | 27.2% (64/235) | 29.4% (32/109) | 0.372 | 23.5% (4/17) | TAT–**CGA**–TGT–GAT–AGC |
| GCA_046635845.1 | *T. saccharovorans* AK-3817$^T$ | 27.2% (64/235) | 29.4% (32/109) | 0.372 | 23.5% (4/17) | TAT–**CGA**–TGT–GAT–AGC |
| GCA_023256315.1 | UBA168 sp011055275 | 28.1% (66/235) | 31.2% (34/109) | 0.403 | 23.5% (4/17) | TAT–**CGA**–TGT–GAT–AGC |
| GCA_049966675.1 | UBA168 sp049976325 | 42.6% (98/230) | 47.7% (52/109) | 0.758 | 40.0% (6/15) | TAT–**CGA**–TGT–GAT–AGC |
| GCA_049966315.1 | UBA168 sp049976325 | 43.0% (99/230) | 47.7% (52/109) | 0.758 | 40.0% (6/15) | TAT–**CGA**–TGT–GAT–AGC |
| GCA_049976325.1 | UBA168 sp049976325 | 43.0% (99/230) | 47.7% (52/109) | 0.758 | 40.0% (6/15) | TAT–**CGA**–TGT–GAT–AGC |
| GCA_046534355.1 | UBA168 sp046534355 | 47.7% (104/218) | 61.5% (59/96) | 1.284 | 50.0% (8/16) | TAT–**CGA**–TGT–GAT–AGC |
| GCA_049966815.1 | UBA168 sp023256295 | 50.2% (109/217) | 70.9% (73/103) | 2.175 | 52.9% (9/17) | TAT–**CGA**–TGC–GAT–AGC |
| GCA_049967155.1 | UBA168 sp023256375 | 58.2% (128/220) | 68.4% (67/98) | 1.819 | 56.2% (9/16) | TAC–**CGA**–TGT–GAT–AGC |
| GCA_049967575.1 | UBA168 sp023256375 | 58.6% (129/220) | 69.4% (68/98) | 1.944 | 56.2% (9/16) | TAC–**CGA**–TGT–GAT–AGC |

**Table S4b.** Pangenome-wide count of `f__UBA168` genomes ($n = 13$) carrying an internal CGA codon aligned to a conserved arginine across all Swiss-Prot protein families ($\geq 35$% identity, $\geq 50$ aa, $\geq 10$ aa from ends).

| Swiss-Prot Family | Genomes w/ Int. CGA | Interpretation |
| --- | --- | --- |
| **aRF1 (RF1)** | **13 / 13 (100%)** | Sole conserved internal CGA across entire f__UBA168 pangenome |
| GSIA | 3 / 13 (23.1%) | Sporadic / non-conserved across family |
| NAMZ | 3 / 13 (23.1%) | Sporadic / non-conserved across family |
| CTPV | 2 / 13 (15.4%) | Sporadic / non-conserved across family |
| GCST | 2 / 13 (15.4%) | Sporadic / non-conserved across family |
| KAE1B | 2 / 13 (15.4%) | Sporadic / non-conserved across family |
| YSNA | 2 / 13 (15.4%) | Sporadic / non-conserved across family |
| BAS1B | 1 / 13 (7.7%) | Sporadic / non-conserved across family |
| GTPB1 | 1 / 13 (7.7%) | Sporadic / non-conserved across family |
| IF1A | 1 / 13 (7.7%) | Sporadic / non-conserved across family |

### Supplementary Table S5: All 17 Split Chimeric Fusions and 35 Rescued Pseudogenes

**Table S5a.** Complete catalog of all 17 chimeric two-gene fusions split cleanly across internal CGA stops (11 in *T. miroshnichenkoae* MP-3918$^{T}$ → 22 genes; 6 in *T. saccharovorans* AK-3817$^{T}$ → 12 genes). Complete 275-locus (286-row) and 299-locus (305-row) gene-by-gene changelogs are archived in `preprint/reannotation/` (`*_pgap_vs_4stop_changelog.tsv`).

| Type Strain | PGAP Locus | Old aa | Split aa (Stops) | Restored Gene 1 + Gene 2 Annotations |
| --- | --- | ---: | --- | --- |
| *T. miroshnichenkoae* | `PQ610_00495` | 892 | 451 (CGA) + 415 (TAG) | nickel-dependent lactate racemase + Lactate racemase (Swiss-Prot 34.8% id) |
| *T. miroshnichenkoae* | `PQ610_00905` | 723 | 500 (CGA) + 199 (TGA) | aminomethyl-transferring glycine dehydrogenase subunit GcvPB + hypothetical protein |
| *T. miroshnichenkoae* | `PQ610_01655` | 738 | 495 (CGA) + 242 (TAG) | cobyric acid synthase + Adenosylcobinamide-GDP ribazoletransferase (Swiss-Prot 33.6% id) |
| *T. miroshnichenkoae* | `PQ610_02015` | 1354 | 1010 (CGA) + 316 (CGA) | helicase-related protein + hypothetical protein |
| *T. miroshnichenkoae* | `PQ610_02320` | 561 | 320 (CGA) + 240 (TGA) | hypothetical protein + hypothetical protein |
| *T. miroshnichenkoae* | `PQ610_03635` | 586 | 224 (CGA) + 357 (TAG) | ABC transporter substrate-binding protein + hypothetical protein |
| *T. miroshnichenkoae* | `PQ610_04310` | 518 | 387 (CGA) + 112 (TAA) | aconitase X + Phosphomevalonate dehydratase small subunit (Swiss-Prot 53.2% id) |
| *T. miroshnichenkoae* | `PQ610_04660` | 845 | 460 (CGA) + 340 (CGA) | Fe-S cluster assembly protein SufB + Iron-sulfur cluster assembly SufBD family protein MT1508 (Swiss-Prot 28.1% id) |
| *T. miroshnichenkoae* | `PQ610_05630` | 394 | 260 (CGA) + 108 (TGA) | thiamine pyrophosphate-dependent enzyme + hypothetical protein |
| *T. miroshnichenkoae* | `PQ610_05985` | 801 | 400 (CGA) + 383 (TGA) | diaminopimelate decarboxylase + Putative arsenical pump-driving ATPase (Swiss-Prot 36.0% id) |
| *T. miroshnichenkoae* | `PQ610_06540` | 767 | 526 (CGA) + 155 (CGA) | cation:proton antiporter + hypothetical protein |
| *T. saccharovorans* | `PRZ02_00645` | 580 | 339 (CGA) + 240 (TGA) | DUF87 domain-containing protein + hypothetical protein |
| *T. saccharovorans* | `PRZ02_01310` | 742 | 495 (CGA) + 245 (CGA) | cobyric acid synthase + Adenosylcobinamide-GDP ribazoletransferase (Swiss-Prot 30.0% id) |
| *T. saccharovorans* | `PRZ02_02280` | 990 | 341 (CGA) + 647 (TGA) | DUF2079 domain-containing protein + hypothetical protein |
| *T. saccharovorans* | `PRZ02_02510` | 615 | 297 (CGA) + 317 (TGA) | transketolase + Putative transketolase C-terminal section (Swiss-Prot 46.6% id) |
| *T. saccharovorans* | `PRZ02_04630` | 527 | 394 (CGA) + 132 (TAG) | aconitase X + Phosphomevalonate dehydratase small subunit (Swiss-Prot 53.9% id) |
| *T. saccharovorans* | `PRZ02_06800` | 476 | 332 (CGA) + 109 (CGA) | hypothetical protein + hypothetical protein |

### Supplementary Table S5b: All 35 Rescued “Missing C-Terminus” Pseudogenes

Complete catalog of all 35 PGAP “missing C-terminus” pseudogenes rescued cleanly to downstream CGA stops (16/21 [76.2%] in *T. miroshnichenkoae* MP-$3918^T$; 19/24 [79.2%] in *T. saccharovorans* AK-$3817^T$).

| Type Strain | PGAP Locus | Contig (Strand) | Length Change | Stop | Product Annotation |
| --- | --- | --- | --- | --- | --- |
| *T. miroshnichenkoae* | PQ610_00145 | CP117708.1 (-) | 653 → 684 (+31 aa) | CGA | GH116 family glycosyl hydrolase |
| *T. miroshnichenkoae* | PQ610_00285 | CP117708.1 (-) | 176 → 176 (+0 aa) | CGA | dCTP deaminase |
| *T. miroshnichenkoae* | PQ610_00685 | CP117708.1 (-) | 358 → 388 (+30 aa) | CGA | cation:proton antiporter |
| *T. miroshnichenkoae* | PQ610_00830 | CP117708.1 (+) | 302 → 337 (+35 aa) | CGA | glycosyl hydrolase 53 family protein |
| *T. miroshnichenkoae* | PQ610_00915 | CP117708.1 (-) | 131 → 134 (+3 aa) | CGA | glycine cleavage system protein GcvH |
| *T. miroshnichenkoae* | PQ610_00950 | CP117708.1 (+) | 94 → 138 (+44 aa) | CGA | hemerythrin domain-containing protein |
| *T. miroshnichenkoae* | PQ610_01460 | CP117708.1 (-) | 116 → 153 (+37 aa) | CGA | hypothetical protein |
| *T. miroshnichenkoae* | PQ610_01800 | CP117708.1 (+) | 58 → 83 (+25 aa) | CGA | Hsp20/alpha crystallin family protein |
| *T. miroshnichenkoae* | PQ610_03035 | CP117708.1 (+) | 178 → 195 (+17 aa) | CGA | hypothetical protein |
| *T. miroshnichenkoae* | PQ610_03220 | CP117708.1 (+) | 288 → 314 (+26 aa) | CGA | NAD(P)-dependent oxidoreductase |
| *T. miroshnichenkoae* | PQ610_03405 | CP117708.1 (+) | 116 → 116 (+0 aa) | CGA | peptidyl-tRNA hydrolase Pth2 |
| *T. miroshnichenkoae* | PQ610_04015 | CP117708.1 (+) | 184 → 186 (+2 aa) | CGA | UbiX family flavin prenyltransferase |
| *T. miroshnichenkoae* | PQ610_05110 | CP117708.1 (-) | 172 → 175 (+3 aa) | CGA | D-lyxose/D-mannose family sugar isomerase |
| *T. miroshnichenkoae* | PQ610_05485 | CP117708.1 (+) | 314 → 324 (+10 aa) | CGA | replication factor C small subunit |
| *T. miroshnichenkoae* | PQ610_05635 | CP117708.1 (-) | 352 → 417 (+65 aa) | CGA | pyruvate synthase |
| *T. miroshnichenkoae* | PQ610_05995 | CP117708.1 (-) | 379 → 380 (+1 aa) | CGA | tryptophan–tRNA ligase |
| *T. saccharovorans* | PRZ02_00105 | JAQQXN010000001.1 (+) | 123 → 128 (+5 aa) | CGA | cytidine deaminase |
| *T. saccharovorans* | PRZ02_00815 | JAQQXN010000001.1 (+) | 47 → 81 (+34 aa) | CGA | AbrB/MazE/SpoVT family DNA-binding domain-containing protein |
| *T. saccharovorans* | PRZ02_01030 | JAQQXN010000001.1 (-) | 246 → 251 (+5 aa) | CGA | sulfite exporter TauE/SafE family protein |
| *T. saccharovorans* | PRZ02_01170 | JAQQXN010000001.1 (-) | 97 → 106 (+9 aa) | CGA | Hsp20/alpha crystallin family protein |
| *T. saccharovorans* | PRZ02_01445 | JAQQXN010000001.1 (-) | 260 → 278 (+18 aa) | CGA | TIM barrel protein |
| *T. saccharovorans* | PRZ02_01990 | JAQQXN010000001.1 (+) | 127 → 134 (+7 aa) | CGA | glycine cleavage system protein GcvH |
| *T. saccharovorans* | PRZ02_02060 | JAQQXN010000001.1 (-) | 422 → 430 (+8 aa) | CGA | xylose isomerase |
| *T. saccharovorans* | PRZ02_02255 | JAQQXN010000001.1 (+) | 339 → 367 (+28 aa) | CGA | cation:proton antiporter |
| *T. saccharovorans* | PRZ02_02350 | JAQQXN010000001.1 (+) | 145 → 153 (+8 aa) | CGA | FkbM family methyltransferase |
| *T. saccharovorans* | PRZ02_02455 | JAQQXN010000001.1 (-) | 286 → 305 (+19 aa) | CGA | carbohydrate kinase family protein |
| *T. saccharovorans* | PRZ02_02615 | JAQQXN010000001.1 (+) | 323 → 334 (+11 aa) | CGA | 3-deoxy-7-phosphoheptulonate synthase |
| *T. saccharovorans* | PRZ02_04265 | JAQQXN010000002.1 (-) | 284 → 325 (+41 aa) | CGA | diphthamide biosynthesis enzyme Dph2 |
| *T. saccharovorans* | PRZ02_04275 | JAQQXN010000002.1 (+) | 130 → 130 (+0 aa) | CGA | translation initiation factor IF-5A |
| *T. saccharovorans* | PRZ02_04345 | JAQQXN010000002.1 (+) | 184 → 186 (+2 aa) | CGA | UbiX family flavin prenyltransferase |
| *T. saccharovorans* | PRZ02_04635 | JAQQXN010000002.1 (-) | 399 → 410 (+11 aa) | CGA | HD domain-containing protein |
| *T. saccharovorans* | PRZ02_05035 | JAQQXN010000002.1 (+) | 89 → 89 (+0 aa) | CGA | UPF0147 family protein |
| *T. saccharovorans* | PRZ02_05390 | JAQQXN010000002.1 (-) | 172 → 175 (+3 aa) | CGA | D-lyxose/D-mannose family sugar isomerase |
| *T. saccharovorans* | PRZ02_06280 | JAQQXN010000004.1 (+) | 314 → 324 (+10 aa) | CGA | replication factor C small subunit |
| *T. saccharovorans* | PRZ02_06445 | JAQQXN010000004.1 (+) | 169 → 178 (+9 aa) | CGA | cob(I)yrinic acid a,c-diamide adenosyltransferase |

### Supplementary Table S6: Prioritized LC–MS/MS Proteomics Targets in *T. miroshnichenkoae*

Complete catalog of all 18 prioritized wet-lab proteomics loci in axenic *T. miroshnichenkoae* MP-3918$^{T}$ (`preprint/reannotation/wetlab_lcms_targets.tsv`): 17 strictly non-tryptic ($\geq 6$-aa, non-K/R C-terminal) CGA-terminated peptides that gain a $+156.10$ Da arginine shift (or readthrough extension) under Table 11, plus parallel single-protease Glu-C ($NH_4HCO_3$ pH 7.8) and trypsin digests discriminating full-length Arg112 (3AGK R123) readthrough from 1–111 aa self-termination in single-copy aRF1 (`PQ610_04475`; carbamidomethyl-Cys $+57.02$ Da). Because Glu-C cleavage at the E101–P102 (Glu–Pro) bond before the tandem diproline (`VLE|PPK`) is strongly inhibited, the primary Glu-C products cleave upstream at E96–I97 (1 missed cleavage at E101–P102: 33-aa 3960.03 Da full-length vs. 15-aa 1822.02 Da truncated; minor partial E101-cleaved species: 28-aa 3358.68 Da vs. 10-aa 1220.67 Da), while the separate trypsin-only digest (K104–P105 resistant, 0 mc) independently resolves 1–111 aa (2052.11 Da) vs. R112-cleaved readthrough (2208.21 Da).

| Locus | Class | Product | Protease | Diagnostic 4-Stop Peptide | 4-Stop $[M+H]^+$ | T11 / Alt $[M+H]^+$ |
|---|---|---|---|---|---|---|
| `PQ610_04475` | aRF1 R112 | peptide chain release factor aRF-1 (R112 = 3AGK R123 = CGA) | Glu-C / Tryp. (sep.) | `Glu-C (I97--E129, 1 mc @ E101--P102):` `IFVLEPPKPVPFYLYRCDSRFYLDPLLASLSDE` (full) vs. `IFVLEPPKPVPFYLY` (1–111); `Tryp (0 mc):` `TEIFVLEPPKPVPFYLY` | Glu-C: 3960.03 / 1822.02 (minor E101: 3358.68 / 1220.67); Tryp: 2052.11 | Tryp R112: 2208.21 |
| `PQ610_01040` | 3’ C-term | TrpB-like pyridoxal phosphate-dependent enzyme | Trypsin (1 mc) | `ITIAFNLSGHGLLDLSFYEKMEGIT` | 2769.42 | 2925.52 |
| `PQ610_03405` | Rescued pseudo. | peptidyl-tRNA hydrolase Pth2 | Trypsin (1 mc) | `GIPVHEVVDMGLTEVPPGSVTCAALGPAPSSSLDPFTGNLKLL` | 4343.23 | 4499.33 |
| `PQ610_05485` | Rescued pseudo. | replication factor C small subunit | Trypsin (1 mc) | `RAATGT` | 576.31 | 732.41 |
| `PQ610_00915` | Rescued pseudo. | glycine cleavage system protein GcvH | Trypsin (0 mc) | `AYEEMVVGH` | 1034.46 | 1190.56 |
| `PQ610_04015` | Rescued pseudo. | UbiX family flavin prenyltransferase | Trypsin (1 mc) | `ALSLLGIENDLYKEWNG` | 1934.99 | 2091.09 |
| `PQ610_00145` | Rescued pseudo. | GH116 family glycosyl hydrolase | Trypsin (1 mc) | `EMLQKGQ` | 833.42 | 989.52 |
| `PQ610_00830` | Rescued pseudo. | glycosyl hydrolase 53 family protein | Trypsin (0 mc) | `ASAGSKP` | 617.33 | 773.43 |
| `PQ610_04660_1` | Split fusion | Fe-S cluster assembly protein SufB | Trypsin (1 mc) | `IVETEVKNGVA` | 1158.64 | 1314.74 |
| `PQ610_01400` | 3’ C-term | serine–tRNA ligase | Trypsin (1 mc) | `DKITPP` | 670.38 | 826.48 |
| `PQ610_02395` | 3’ C-term | 50S ribosomal protein L14e | Trypsin (0 mc) | `DEEELLAILGA` | 1172.60 | 1328.71 |
| `PQ610_02435` | 3’ C-term | 30S ribosomal protein S5 | Trypsin (1 mc) | `QEDWSRL` | 933.44 | 1089.54 |
| `PQ610_02480` | 3’ C-term | 50S ribosomal protein L24 | Trypsin (1 mc) | `AQQSAALPQQAEGQKQEGEQ` | 2126.01 | 2282.11 |
| `PQ610_02635` | 3’ C-term | histidine–tRNA ligase | Trypsin (0 mc) | `AHEQAEADESSLLSQLGFGEIGPS` | 2472.15 | 2628.25 |
| `PQ610_03050` | 3’ C-term | DNA polymerase domain-containing protein | Trypsin (0 mc) | `GWLEDGV` | 775.36 | 931.46 |
| `PQ610_03950` | 3’ C-term | 50S ribosomal protein L16 | Trypsin (1 mc) | `AEKVVE` | 674.37 | 830.47 |
| `PQ610_05280` | 3’ C-term | V-type ATP synthase subunit A | Trypsin (0 mc) | `SLSGEID` | 720.34 | 876.44 |
| `PQ610_06185` | 3’ C-term | translation elongation factor | Trypsin (1 mc) | `VVGYAIMSGRM` | 1183.60 | 1339.70 |

### Supplementary Note S1: Proposed NCBI Genetic Code Table Specification

Formal NCBI `wprintgc.cgi` and ASN.1 `Genetic-code-table` (`gc.prt`) specification for the four-stop *Tardisphaera* (`f__UBA168`) archaeal genetic code, including mandatory INSDC `/transl_except` coordinates for single-copy aRF1 R123 (verbatim from `preprint/reannotation/tardisphaera_genetic_code_table.txt`).

```
================================================================================
PROPOSED NCBI GENETIC CODE TABLE SPECIFICATION
================================================================================

Proposed Name:     The Tardisphaera (Marsarchaeales f__UBA168) Archaeal Code
Proposed ID:       Pending NCBI assignment (next available integer; variant of Table 11)
Taxonomic Scope:   Archaea; Thermoproteota; Thermoproteia (class Tardisphaeria);
                   Marsarchaeales (order Tardisphaerales); family f__UBA168
                   (family Tardisphaeraceae; GTDB R232), including cultured genus
                   Tardisphaera:
                     - Tardisphaera miroshnichenkoae MP-3918T (GCA_050886295.1; CP117708.1)
                     - Tardisphaera saccharovorans AK-3817T   (GCA_046635845.1; JAQQXN01)
                   and 11 environmental MAGs in f__UBA168 (13/13 high-quality genomes).
                   (Note: CGA -> Stop has also been independently proposed in
                   two uncultivated Asgard archaeal MAGs of Njordarchaeales
                   JAMOTR01, Melnykov 2026 PNAS 10.1073/pnas.2610659123, though
                   with a distinct aRF1 remodeling architecture.)

Summary of Change from Standard Archaeal Code (NCBI transl_table=11):
  - Codon CGA (Arg -> Ter/*): Reassigned from Arginine (R) to translation
    termination (*), yielding a four-stop archaeal code (TAA, TAG, TGA, CGA).
  - All other 63 codons retain standard Table 11 assignments.
  - Alternative initiation codons follow standard Table 11 archaeal usage
    (ATG, GTG, TTG primary; full Table 11 start set listed below).

--------------------------------------------------------------------------------
1. NCBI wprintgc.cgi 64-Codon Representation
--------------------------------------------------------------------------------
    AAs  = FFLLSSSSYY**CC*WLLLLPPPPHHQQRR*RIIIMTTTTNNKKSSRRVVVVAAAADDEEGGGG
  Starts = ---M---------------M------------MMMM---------------M------------
  Base1  = TTTTTTTTTTTTTTTTCCCCCCCCCCCCCCCCAAAAAAAAAAAAAAAAGGGGGGGGGGGGGGGG
  Base2  = TTTTCCCCAAAAGGGGTTTTCCCCAAAAGGGGTTTTCCCCAAAAGGGGTTTTCCCCAAAAGGGG
  Base3  = TCAGTCAGTCAGTCAGTCAGTCAGTCAGTCAGTCAGTCAGTCAGTCAGTCAGTCAGTCAGTCAG

  (Strict archaeal start subset [ATG, GTG, TTG only]:
  Starts = ---M-------------------------------M---------------M------------)

--------------------------------------------------------------------------------
2. NCBI ASN.1 Genetic-code-table Entry (prt.prt / gc.prt format)
--------------------------------------------------------------------------------
{
  name "Tardisphaera Archaeal" ,
  name "Tardisphaera (Marsarchaeales f__UBA168) 4-Stop Archaeal Code" ,
  id <PENDING> ,
  ncbieaa  "FFLLSSSSYY**CC*WLLLLPPPPHHQQRR*RIIIMTTTTNNKKSSRRVVVVAAAADDEEGGGG",
  sncbieaa "---M---------------M------------MMMM---------------M------------"
  -- Base1  TTTTTTTTTTTTTTTTCCCCCCCCCCCCCCCCAAAAAAAAAAAAAAAAGGGGGGGGGGGGGGGG
  -- Base2  TTTTCCCCAAAAGGGGTTTTCCCCAAAAGGGGTTTTCCCCAAAAGGGGTTTTCCCCAAAAGGGG
  -- Base3  TCAGTCAGTCAGTCAGTCAGTCAGTCAGTCAGTCAGTCAGTCAGTCAGTCAGTCAGTCAGTCAG
}

--------------------------------------------------------------------------------
3. Mandatory Locus-Specific Exception (/transl_except)
--------------------------------------------------------------------------------
Every f__UBA168 genome (13/13) retains a single conserved internal CGA codon
inside the single-copy peptide chain release factor gene aRF1 at Arg123
(invariant Arg across o__Marsarchaeales, 32/32; 76.6% Arg across 432 archaeal
genomes; 3AGK numbering; Arg112 in MP-3918T PQ610_04475; L126 in human eRF1)
within the conserved Y-[CGA]-CDS motif (391-401 aa protein; 0/19 sister
f__Marsarchaeaceae genomes use CGA at this site, Fisher exact P = 2.9e-9).

Under this 4-stop code, aRF1 MUST be annotated with an explicit INSDC
/transl_except qualifier decoding that single internal CGA as Arg:
  - Tardisphaera miroshnichenkoae MP-3918T (CP117708.1, locus PQ610_04475, +):
      /transl_except=(pos:838655..838657,aa:Arg)
  - Tardisphaera saccharovorans AK-3817T (JAQQXN010000002.1, locus PRZ02_04800, +):
      /transl_except=(pos:261837..261839,aa:Arg)
```
